# Dual-modified mRNAs with streamlined production and attenuated host response

**DOI:** 10.64898/2026.12.24.776711

**Authors:** Chu T. Thu, Richard J. Mitchell, Supuni Thalalla Gamage, Nikhil Dhar, Kiall F. Suazo, Thorkell Andresson, Martin J. Schnermann, Nikolai Eroshenko, Jordan L. Meier

## Abstract

Modified nucleobases are a cornerstone of modern synthetic messenger RNA (mRNA) therapeutics. While the field has converged on the use of N1-methylpseudouridine (m^1^Ψ), many other modifications from nature’s palette remain to be explored. Here we report the characterization of a dual-modified mRNA architecture that combines N4-acetylcytidine (ac^4^C) and 5-hydroxymethyluridine (hm^5^U). Quantitative proteomic profiling reveals that m^1^Ψ, ac^4^C, and dual-modified transcripts engage distinct repertoires of RNA-binding proteins, with dual modification producing a distinct reduction in engagement. Dual modification suppresses the formation of double-stranded RNA (dsRNA) during in vitro transcription (IVT), yielding mRNAs with reduced immunostimulatory contaminants without chromatographic purification. In vitro and in vivo analysis indicates this property enables dual-modified reporter mRNAs to maintain consistent protein production without additional purification steps in vitro and in vivo. A dual-modified mRNA construct is well tolerated at doses up to 40 micrograms in mice, with expression increasing with dose. These data provide an independent assessment of a modification chemistry entering human testing and demonstrate that nucleobase modifications can be leveraged to reduce the need for downstream processing, providing an additional tool for synthetic mRNA applications prioritizing manufacturing simplicity or tolerability.

## Introduction

Nucleotide modifications are central to mRNA medicines, providing a means to tune protein expression and innate immune recognition (Fig. 1a).^1-3^ These properties are influenced by both the synthetic transcript and any other components co-delivered with it, including adjuvants, carriers, and byproducts.^4,5^ Previous studies have found the use of pseudouridine (Ψ) and N1-methylpseudouridine (m^1^Ψ) triphosphate during in vitro transcription (IVT) can reduce the formation of double-stranded RNA (dsRNA) known to stimulate innate immune pathways.^6,7^ This provides a mechanism whereby modified nucleotides can enhance mRNA performance by making complementary contributions to both translation and production purity. Comprehensively evaluating these contributions is critical to understanding how RNA modifications can be used to tune protein production.

**Figure 1.**
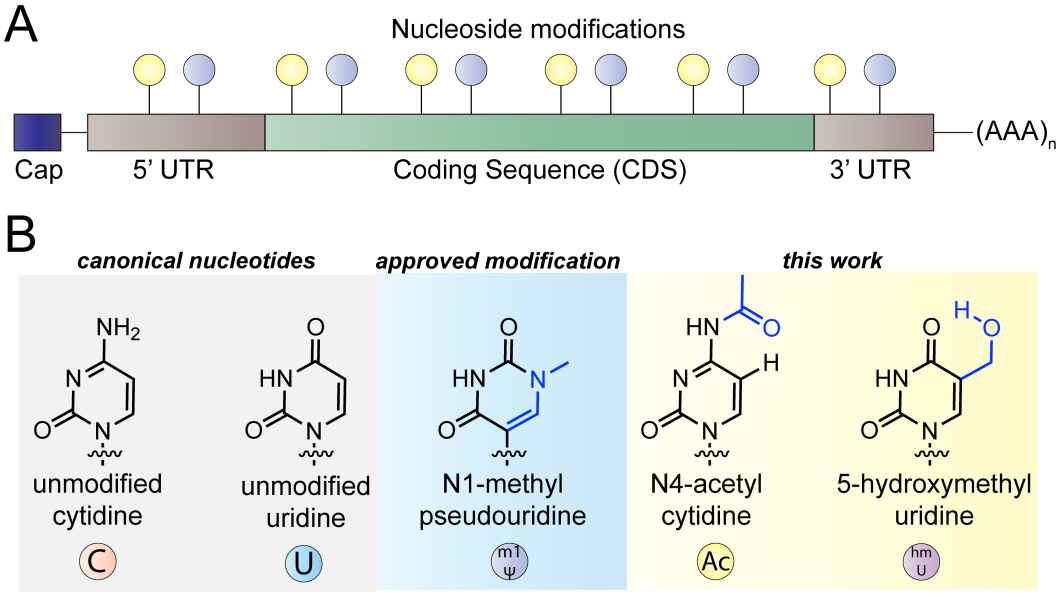
Nucleobase modifications in synthetic mRNA. **(A)** Schematic of a synthetic mRNA transcript showing the 5′ cap, untranslated regions (UTRs), coding sequence (CDS), and poly(A) tail, with nucleoside modifications distributed throughout. **(B)** Chemical structures of the canonical and modified cytidine and uridine nucleosides examined in this study.

The chemical diversity of naturally occurring RNA modifications offers a rich source of inspiration for tuning the properties of therapeutic transcripts across multiple axes.^8^ Previous work from our group has demonstrated that N4-acetylcytidine (ac^4^C; Fig. 1b) can reduce the immunogenicity of synthetic mRNAs via an uncharacterized mechanism,^9^ a finding recently confirmed by others.^10^ During the course of our follow-up studies, we became aware of a dual-modified mRNA architecture combining ac^4^C with 5-hydroxymethyluridine (hm^5^U; Fig. 1b) that has advanced to human testing in a Phase 1 dose-escalation trial of an mRNA vaccine candidate.^11^ Dual-modified mRNAs were explored early in the timeline of synthetic mRNA technology before being largely set aside in favor of m^1^Ψ.^12,13^ Given the incomplete characterization of such architectures, as well as the significance of the first administration of an ac^4^C-containing mRNA in humans, we initiated an open-science collaboration to independently evaluate this chemistry, with a specific focus on characterizing the effects of dual ac^4^C/hm^5^U modification on immune recognition and in vivo protein production.

Here we report the characterization of dual-modified mRNAs with streamlined production and attenuated host response. Proteomic profiling indicates that dual ac^4^C/hm^5^U modification distinctly reduces the engagement of RNA-binding proteins relative to m^1^Ψ or ac^4^C modification alone. Reduced association with PKR suggested the potential for dual modification to diminish dsRNA byproducts during IVT, a hypothesis we subsequently confirmed across multiple constructs. In vitro analysis of eGFP expression across two cell lines found unmodified mRNAs require chromatographic removal of dsRNA to achieve maximal activity; in contrast dual-modified architectures reach their expression ceiling using a streamlined workflow that does not require this step. This observation extrapolates to in vivo protein production, where we find that luciferase reporters harboring detectable dsRNA produce significantly more protein following cellulose chromatography, whereas dual-modified mRNA shows consistent expression regardless of purification. Finally, we show the minimal immunogenicity of dual-modified mRNA supports dose-dependent protein production at treatments of up to 40 micrograms in mice. Collectively, these findings provide independent characterization of a modification architecture currently under clinical evaluation and suggest dual modification may be useful for applications that prioritize manufacturing simplicity, tolerability, and immune evasion.

## Results

### Dual modifications remodel the mRNA-protein interactome

Interactions between mRNA and RNA-binding proteins are a primary determinant of transcript fate, governing translation efficiency, stability, and immunogenicity (Fig 2a).^14^ To define how each modification architecture influences these interactions, we prepared a panel of mRNA proteomic pulldown probes by carrying out IVT of a luciferase reporter in the presence of canonical or modified NTPs, followed by co-transcriptional introduction of a ‘Cap 1’ 5’ cap using CleanCap AG. T4 RNA ligase was used to introduce a 3’-desthiobiotin moiety and enable affinity capture.^15^ To better isolate modification-driven effects, transcripts were subjected to cellulose chromatography to remove dsRNA prior to analysis.^16^ Affinity-tagged mRNAs were incubated with lysates isolated from RAW 264.7 macrophages, captured on streptavidin beads, and analyzed by quantitative tandem mass tag (TMT) mass spectrometry (Fig. 2b).

**Figure 2.**
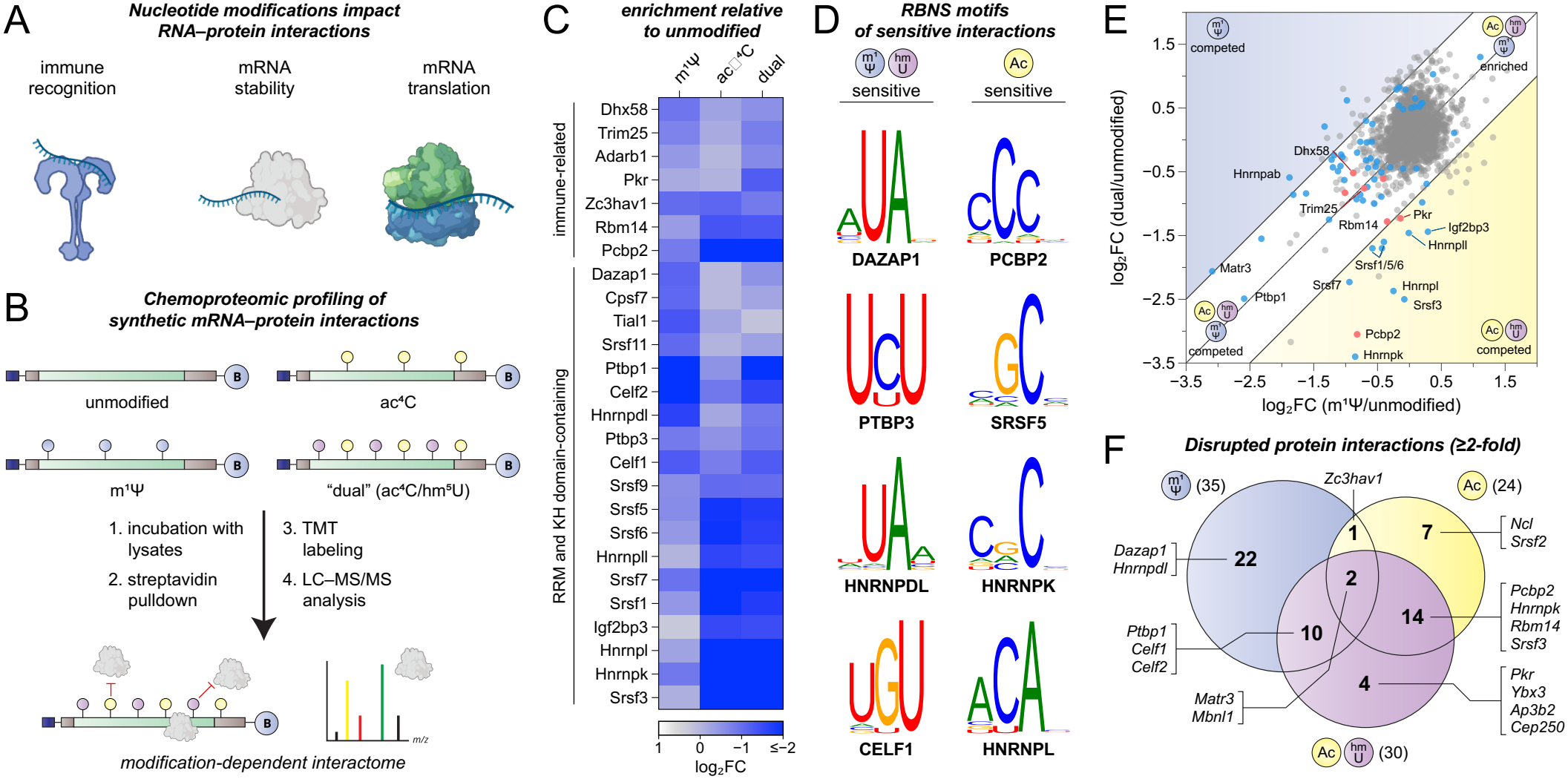
Dual modifications remodel the mRNA-protein interactome. **(A)** RNA-binding proteins govern key aspects of mRNA fate including immune recognition, stability, and translation. **(B)** Chemoproteomic workflow: mRNAs bearing canonical or modified nucleosides were 3′-desthiobiotinylated, incubated with RAW 264.7 lysates, captured on streptavidin beads, and analyzed by TMT mass spectrometry. **(C)** Heatmap showing protein enrichment relative to unmodified mRNA for immune-related and RRM/KH domain-containing RNA-binding proteins. **(D)** RNA Bind-n-Seq (RBNS) motifs for selected modification-sensitive interactors, grouped by m^1^Ψ-sensitive (left) and ac4C-sensitive (right) proteins. **(E)** Scatter plot comparing fold-change values for dual-modified versus m^1^Ψ mRNA relative to unmodified controls; proteins competed by both modifications (center region; white), m^1^Ψ only (blue), or dual only (yellow) are indicated, with immune-related and RRM/KH domain-containing RBPs colored red and blue, respectively. **(F)** Venn diagram of proteins competed at least two-fold by each modification, showing shared and unique interactors.

Comparison of modified versus unmodified mRNAs revealed distinct interaction profiles (Fig. 2c, Fig. S1, Table S1). m^1^Ψ mRNA demonstrated reduced association with Trim25, consistent with recent observations identifying this protein as an m^1^Ψ-sensitive RNA sensor.^17^ Capture of Trim25 was similarly impeded by dual ac^4^C/hm^5^U modification, suggesting hm^5^U may recapitulate this effect. In contrast, ac^4^C preferentially reduces binding of a separate class of proteins including PCBP2 and HNRNPK, whose cognate motifs from RNA Bind-n-Seq experiments are enriched in cytidine (Figure 2c-d).^18^ Decreased binding of these proteins was recapitulated by the dual modification, suggesting ac^4^C’s effects are largely retained in this context. When m^1^Ψ and dual-modified interactomes were compared directly, most differentially bound proteins clustered in the quadrant unique to dual modification (lower right, Fig. 2e), suggesting cytidine and uridine base chemistries can act additively. Venn analysis of proteins competed at least two-fold confirmed the dual modification affects a distinct set of interactors, encompassing subsets both shared with and distinct from each single modification (Fig. 2f). Of note, this analysis was conducted in whole cell extracts and some affected RBPs (e.g., PCBP1/2) localize predominantly in the nucleus, where they would not be expected to encounter exogenously delivered synthetic mRNA.^19^ Thus, the profile of modification-sensitive interactions in cells may differ significantly from the candidates observed here. However, purely from a molecular recognition perspective, these results indicate the ability of nucleobase-modified mRNAs to produce distinct protein interaction signatures, with dual modification displaying the broadest range of effects.

### Modification chemistry differentially impacts dsRNA formation

An unexpected observation from our pulldown studies was the reduced interaction of PKR with the dual-modified mRNA probe (Fig. 2c and S1A). Given that PKR has been shown to recognize extended segments of dsRNA,^20,21^ we hypothesized its interaction may reflect the differential production of dsRNA impurities – potentially persisting even after cellulose chromatography – from our individual IVT preparations. To test this, we probed luciferase mRNAs produced in the presence of canonical or modified NTPs for the presence of dsRNA by dot blot using the commercial J2 anti-dsRNA antibody (Fig. 3a-b).^22^ Unmodified and m^1^Ψ transcripts showed detectable dsRNA signal that was reduced by cellulose purification. In contrast, ac^4^C and dual ac^4^C/hm^5^U-modified mRNAs exhibited minimal dsRNA even when sampled directly from precipitated IVT reactions.

**Figure 3.**
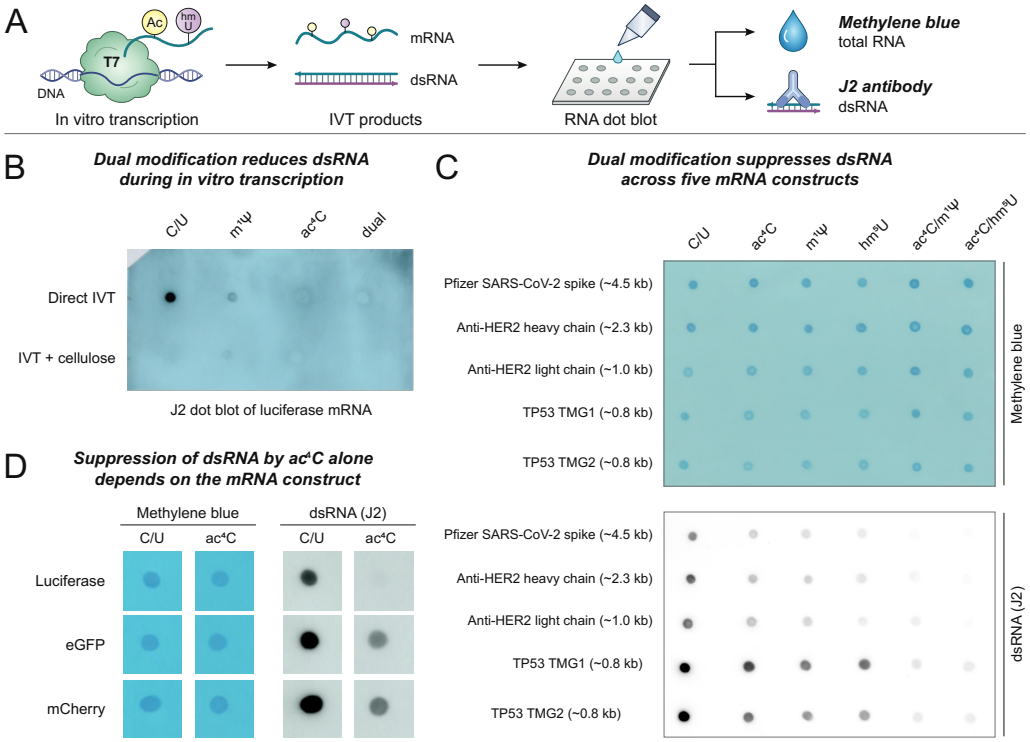
Dual modification (ac^4^C/hm^5^U) suppresses dsRNA formation across diverse mRNA sequences. **(A)** Assay schematic. **(B)** J2 anti-dsRNA dot blot of firefly luciferase (FLuc) mRNAs sampled directly after in vitro transcription (IVT, top) or following cellulose chromatography (bottom). **(C)** Methylene blue staining for total RNA (top) and J2 immunodetection of dsRNA (bottom) across five additional mRNAs prepared with the indicated nucleotide combinations. Dual modification reduces J2 signal across all five constructs. **(D)** Selected spots from matched methylene blue and J2 blots of unmodified (C/U) and ac^4^C-modified reporter mRNAs. ac^4^C alone reduced J2 signal more markedly for FLuc than for eGFP or mCherry.

Prior studies have observed the ability of modified NTPs to reduce dsRNA formation during IVT, potentially by destabilizing intra- or intermolecular base-pairing events that promote 3′-extension and antisense strand synthesis, respectively, by T7 RNA polymerase.^6,23^ To examine the scope of this effect, we assessed IVT products encoding a SARS-CoV-2 spike sequence,^24^ anti-HER2 antibody heavy and light chains,^25^ and two tandem minigene fragments encoding a TP53 antigen^26^ across six nucleotide chemistries (Table S2). Dual ac^4^C/ m^1^Ψ mRNA was included as an additional comparator. Formation of dsRNA was assessed by dot blot, with methylene blue staining serving as a loading control. Singly modified transcripts (m^1^Ψ, ac^4^C, and hm^5^U) showed reduced but detectable dsRNA, while dual-modified transcripts generally displayed greater suppression (Fig. 3c and S2). In contrast to the luciferase reporter, ac^4^C alone did not fully suppress dsRNA production (Fig. 3d and S3). Across chemistries, we observed that shorter mRNA constructs (e.g. TP53 tandem minigenes, ∼800-nt) generally produced more dsRNA than longer constructs (e.g. spike mRNA, >4000 nt). At equal mass, shorter transcripts provide more 3’ ends that could serve as substrates for self-primed extension by T7 RNA polymerase, potentially contributing to increased dsRNA formation.^27,28^ Reduced J2 signal is consistent with lower dsRNA; however, modification or secondary structure differences may also contribute to differential antibody detection.^22,29^ These results specify the ability of dual-modified, ac4C-containing architectures to suppress formation of detectible dsRNA byproducts across multiple mRNA designs.

### Dual modification uncouples protein production from dsRNA depletion in HEK-293T cells

To evaluate how modification profile and dsRNA content impact functional outcomes, we next assessed each architecture for its ability to produce protein in two cell models: HEK-293T cells, which have low basal MDA5 expression and mount a weak response to transfected dsRNA,^30,31^ and A549-Dual lung epithelial cells, which retain endogenous dsRNA-sensing pathways and report downstream NF-κB activation (Fig. 4a).^5^ To facilitate comparisons to literature data, we employed a strong 5’-UTR^12^ with a canonical 5’-GCCACC-3’ Kozak sequence,^32^ a β-globin UTR,^33^ and an eGFP reporter. Following capping and polyadenylation, each preparation was split. One aliquot received no further purification (‘streamlined’) and one was subjected to cellulose chromatography (‘cellulose’) in order to deplete dsRNA. ELISA quantification revealed dsRNA was highest in unmodified mRNA (5.86% of total RNA by mass), followed by hm^5^U (1.33%), ac^4^C (1.13%) and m^1^Ψ (0.91%). Dual-modified mRNA was at assay background. Cellulose chromatography reduced dsRNA by 77% in unmodified mRNA, 70% in hm^5^U mRNA and 49% in ac^4^C mRNA, and brought the m^1^Ψ signal to background (Fig. S4a-b, Table S3). The final panel members, consisting of five chemistries across two purification protocols, were individually transfected at 50 ng per well into each cell model and monitored for production of fluorescence over 18 h (Fig. 4b-c).

**Figure 4.**
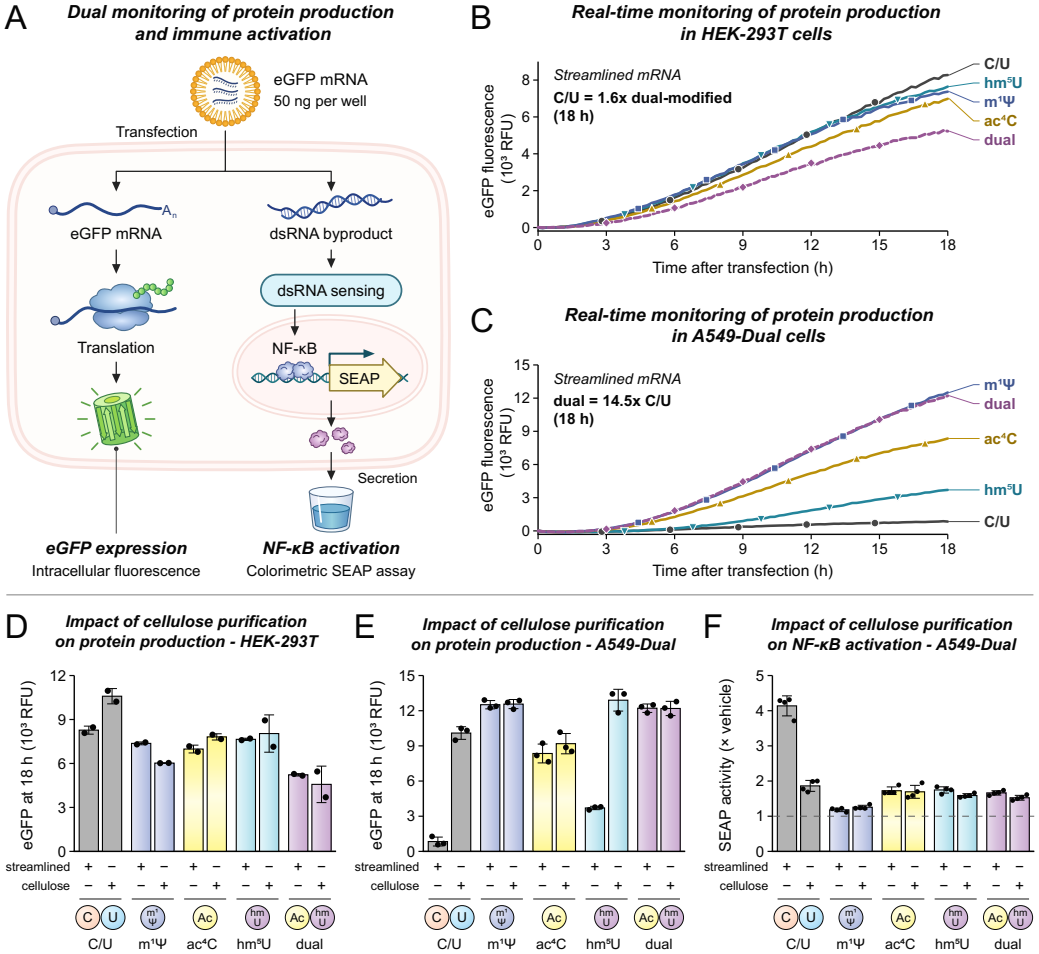
In vitro assessment of protein production and immune activation by dual-modified mRNA. **(A)** In vitro assay schematic. Protein expression was assessed by intracellular eGFP fluorescence (HEK-293T and A549-Dual) and NF-κB activation was assessed by colorimetric detection of secreted embryonic alkaline phosphatase (SEAP) in the culture medium of A549-Dual cells. **(B, C)** eGFP expression over 18 h in HEK-293T **(B)** and A549-Dual **(C)** cells transfected with mRNAs prepared without cellulose chromatography (streamlined, 50 ng per well). Dual-modified (ac^4^C/hm^5^U) mRNA produced the least eGFP in HEK-293T cells but yielded levels comparable to m^1^Ψ mRNA in A549-Dual cells. **(D, E)** eGFP expression at 18 h for each modification with and without cellulose purification. Cellulose purification increased expression from unmodified mRNA by 28% in HEK-293T cells (D) and 12-fold in A549-Dual cells **(E)**. **(F)** SEAP activity relative to vehicle (dashed line). Modified mRNAs assayed in this study elicited little NF-κB activation with or without cellulose purification. Curves show mean fluorescence (n = 2 in B and 3 in C). Bars show mean ± SD. Dots represent individual measurements (n = 2, 3 and 4 per condition in D, E and F, respectively).

First focusing on HEK-293T cells, we found modifications to have relatively modest effects on protein production. As an example, the strongest (unmodified) and most weakly (dual-modified) expressing panel members of the streamlined panel exhibited a fluorescence difference of ∼1.6-fold (Fig. 4b and S4c). Previous work has suggested that ac^4^C at the −1 position of the Kozak sequence can constrain the translation of ac^4^C mRNAs.^34^ However, analysis of FLuc constructs in which this position was substituted with all four bases did not display any ac^4^C-specific effect, suggesting this attribute is not a primary determinant of expression in our panel (Fig. S5). Consistent with their higher dsRNA content, mean fluorescence after cellulose chromatography was higher for unmodified (+28%), ac4C (+12%), and hm^5^U (+5%) transcripts. In contrast, m^1^Ψ and dual-modified mRNA expression was not improved by additional purification and actually decreased slightly (Fig. 4d). These results indicate dsRNA purification requirements vary with mRNA modification chemistry, with dual ac^4^C/hm^5^U and m^1^Ψ eGFP transcripts showing reduced dependence on this step.

### Dual modification uncouples immune activation from dsRNA depletion in A549 cells

To better understand the immunostimulatory potential of our panel, we next assayed each mRNA in A549-Dual reporter cells. In this model, engagement of dsRNA receptors (e.g. RIG-I, MDA-5, TLR3) drives NF-κB-mediated transcription of a secreted embryonic alkaline phosphatase (SEAP) reporter. This allows immune activation to be monitored via two readouts: protein production, which dsRNA sensing can limit through eIF2α phosphorylation^35^ or activation of OAS–RNase L,^36^ and colorimetric detection of SEAP activity, which serves as a proxy for NF-κB activation. Broader disparities in protein production were observed in A549-Dual compared to HEK-293T cells, with streamlined m^1^Ψ and dual-modified mRNA preparations producing >10-fold more fluorescence than unmodified transcripts and reaching similar expression levels (Fig. 4c). Cellulose purification increased eGFP expression from the unmodified RNA ∼12-fold (Fig. 4e), implicating dsRNA as a primary determinant. Consistent with this, across the ten mRNA preparations dsRNA was anticorrelated with both eGFP fluorescence (Spearman ρ = −0.70; Fig. S4d) and ATP measured by CellTiter-Glo (ρ = −0.72; Fig. S4e). These associations persist even after exclusion of the streamlined unmodified preparation, which had the highest dsRNA content (ρ = −0.58 and −0.62, respectively). Higher dsRNA content positively correlated with NF-κB reporter activity (ρ = 0.79; Fig. S4f). Unmodified mRNA with streamlined purification elicited the strongest SEAP response (4.1-fold over vehicle), which fell to 1.9-fold after chromatography. In contrast, dual-modified mRNA caused little NF-κB activation under either condition (1.7- and 1.5-fold over vehicle, respectively; Fig. 4f). These data indicate that in immune-replete A549 cells, the amount of protein produced by a synthetic mRNA strongly correlates with dsRNA content. This enables dual and m^1^Ψ-modified eGFP mRNAs to maintain consistent expression regardless of purification.

### Modification chemistry dictates purification requirements for in vivo reporter expression

Finally, we sought to define the relationship between modification chemistry, mRNA purification, and protein production in vivo. Here, we formulated capped and polyadenylated luciferase mRNAs as LNPs either directly (‘streamlined’) or following an additional cellulose chromatography step (‘cellulose’). In contrast to our eGFP studies, m^1^Ψ less efficiently suppressed dsRNA synthesis in the luciferase context (Fig. 3b and S3). Instead, single and dual ac^4^C preparations exhibited the greatest purity among constructs in the streamlined preparation. LNPs were introduced to mice via tail-vein injection and bioluminescence monitored following luciferin administration at 6, 24, and 48 hours (Fig. 5a-c, Table S4). Luciferase signal was strongest at 6 hours and largely decayed by 48 hours across all conditions. When cellulose chromatography was included as a preparation step, m^1^Ψ mRNA produced higher luciferase activity than unmodified mRNA at all time points (Table S5), whereas ac^4^C and dual-modified transcripts showed lower output (Fig. 5d–e). In contrast, using the streamlined preparation ac^4^C mRNA produced the highest luciferase activity, a trait particularly evident at 24 h (Fig. 5d). The superiority of m^1^Ψ over unmodified mRNA was maintained under the streamlined conditions but diminished. The relative expression of m^1^Ψ and ac^4^C mRNAs reversed between workflows (Fig. 5D–F), with cellulose purification improving m^1^Ψ mRNA performance while reducing expression from ac^4^C.

**Figure 5.**
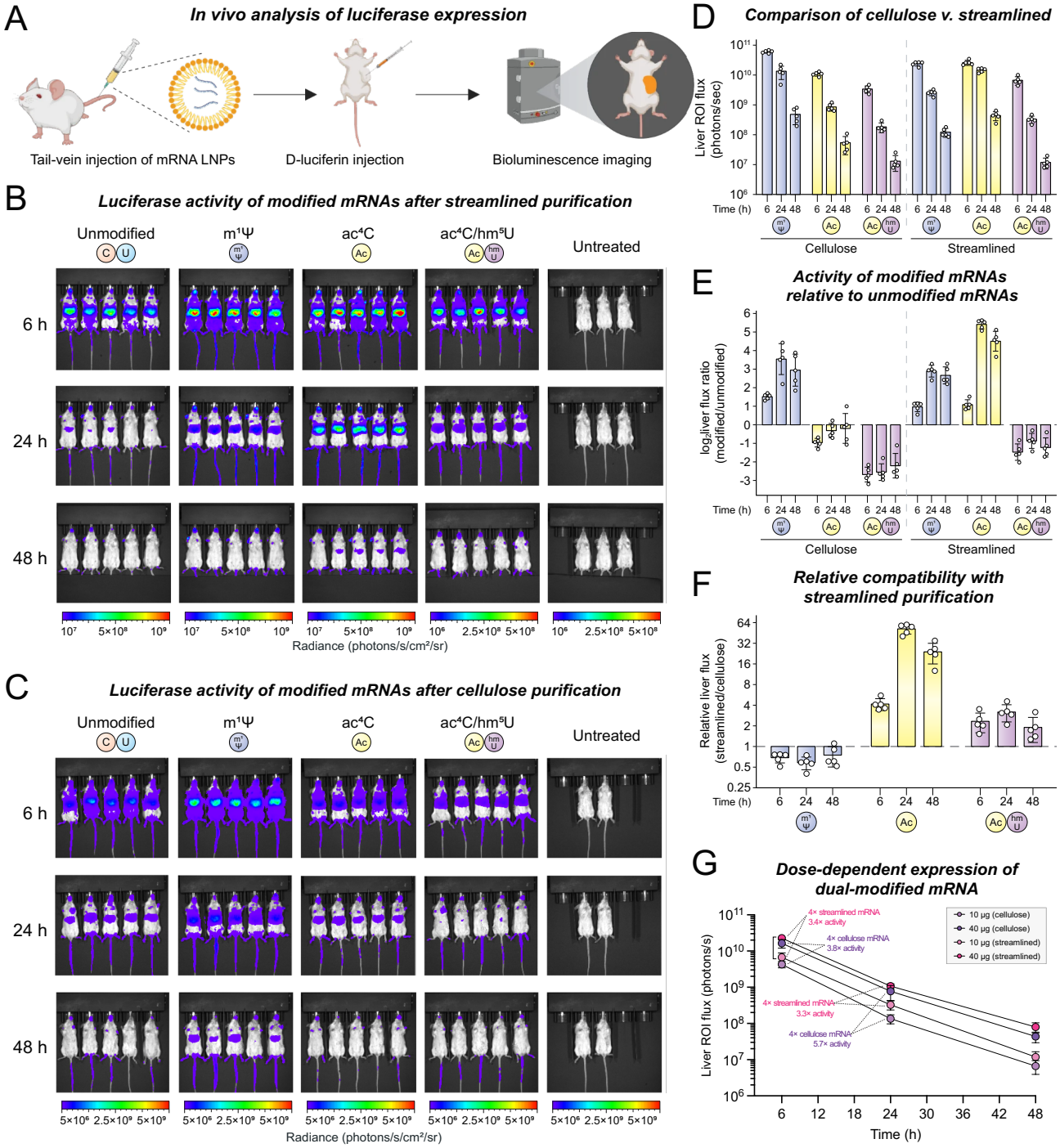
Relative expression of ac^4^C- and m^1^Ψ-modified mRNAs in vivo varies with purification. **(A)** Schematic of in vivo bioluminescence imaging following tail-vein injection of lipid nanoparticles (LNPs) containing firefly luciferase (FLuc) mRNA. **(B, C)** Bioluminescence images acquired 6, 24 and 48 h after administration of 10 *µ*g of streamlined **(B)** or cellulose-purified **(C)** mRNA. Mice received D-luciferin before each imaging session. Radiance scales are shown beneath each column. Radiance scales are uniform with the exception of dual-modified ac^4^C/hm^5^U mRNA and vehicle (Fig. 5b). **(D)** Total photon flux within a rectangular region of interest over the liver. At 24 and 48 h, ac^4^C mRNA yielded the highest signal among streamlined preparations and m^1^Ψ mRNA among cellulose-purified preparations. **(E)** Log_2_ ratio of each mouse’s liver flux to the mean flux of the unmodified mRNA group in the same cohort at the same time point. **(F)** Descriptive comparison across cohorts. Each mouse’s control-normalized flux in the streamlined group was divided by the mean control-normalized flux in the corresponding cellulose group. Ratios were calculated on the linear scale. **(G)** Liver photon flux following administration of 10 or 40 *µ*g of dual-modified (ac^4^C/hm^5^U) mRNA. The higher dose yielded greater mean flux with both workflows. Data in D–G are mean ± SD (n = 5 mice per plotted group, except n = 4 for 40 *µ*g of cellulose-purified mRNA). Open circles in D–F represent individual mice.

Across all conditions, the dual-modified ac^4^C/hm^5^U mRNA architecture showed low dependence on purification but also yielded the smallest amount of luciferase activity of any construct (Fig. 5d–f). This deficit in expression could not be attributed solely to ac^4^C, which alone demonstrated performance superior to dual-modified mRNA in both cellulose-purified and streamlined preparations. Substitution of hm^5^U with m^1^Ψ did not rescue in vivo expression from the dual-modified construct (Fig. S6), suggesting the lower luciferase production by dual ac^4^C/hm^5^U mRNAs reflects a general consequence of dual modification rather than an intrinsic property of hm^5^U. Analysis of the inflammatory cytokine IP-10 in plasma from treated mice found IP-10 was near untreated levels with dual-modified mRNA regardless of purification (Fig. S7). We reasoned that if dual-modified mRNA is non-immunogenic but translationally suboptimal, higher expression might be achieved by simply administering more mRNA, an approach that could be limited by dose-dependent inflammation for more immunogenic nucleic acids. Indeed, we observed that mice tolerated up to 40 *µ*g of dual-modified mRNA without observable adverse effects. Mean hepatic luciferase activity was higher at 40 *µ*g than at 10 *µ*g for both workflows (Fig. 5g and Table S6). These findings support low immunogenicity and graded protein production from dual-modified ac^4^C/hm^5^U mRNAs prepared using streamlined purification protocols.

## Discussion

Here we report an independent characterization of a dual-modified mRNA architecture currently under clinical evaluation. In proteomic studies, we find that dual ac^4^C/hm^5^U modification broadly reduces protein engagement. Whereas m^1^Ψ and ac^4^C individually exhibit selective effects such as reduced Trim25 recovery (m^1^Ψ) or displacement of cytidine binding proteins (ac^4^C), the dual architecture appears to combine these features and extend them further. Although reduced protein engagement by synthetic mRNA is often advantageous (e.g. shielding transcripts from surveillance),^3,17^ RNA-binding proteins also play important roles in translation, localization and stability.^37,38^ Developing methods that can interrogate the physical interactions of synthetic mRNAs within intact cells and help define whether changes in interactome profile are productive or unproductive is an important future goal.

A central finding of our study is that dual-modified transcripts exhibit markedly reduced detectible dsRNA content directly from in vitro transcription, reducing the need for cellulose chromatography or HPLC. This streamlined production profile translates to consistent in vitro and in vivo performance. In contrast, dsRNA suppression by singly modified ac^4^C and m^1^Ψ mRNAs was variable across cargoes. Mice tolerate up to 40 *µ*g of dual-modified mRNA with dose-dependent protein output and no obvious adverse effects.

The current manufacturing paradigm for synthetic mRNA relies on chromatographic purification to remove immunostimulatory dsRNA contaminants,^5,16,39,40^ a requirement that adds cost, reduces yield, and can be difficult to scale. Suppressing dsRNA formation at the point of synthesis (IVT) using commercial T7 RNA polymerases may represent a useful addition to the emerging toolbox of strategies designed to reduce the need for downstream purification.^28,41-44^ This work has implications for the use of ac^4^C as a medicinal chemistry element in synthetic mRNA.^9,10^ Our data indicate that ac^4^CTP can limit the formation of dsRNA during IVT, an effect whose magnitude varies based on the identity of the cargo. This phenomenon may contribute to the reduced immunogenicity of synthetic ac^4^C mRNAs observed in earlier studies where dsRNA was not measured, including from our lab.^9^ Consistent with our prior work, ac^4^C mRNA gave slightly lower protein output than unmodified mRNAs in HEK-293T cells (Fig. 4b).^9^ Although this may appear to contrast with a recent report that ac^4^C improves protein production relative to m^1^Ψ,^10^ many of the conclusions of that study were drawn from synthetic mRNAs harboring UTRs in which cytidine was depleted. In a frameshift reporter using an established 5′-UTR and consensus Kozak, m^1^Ψ mRNAs produced more protein than ac^4^C.^10^ This suggests that ac^4^C’s effects on protein production may be more apparent in poorly expressed mRNAs. Consistent with this, our prior studies found ac^4^C benefited the expression of an uncapped reporter construct.^9^ For most mRNAs, the extent to which modifications can increase maximal protein expression over what is achievable by sequence engineering alone remains to be determined. Our results reaffirm^6^ production of dsRNA during IVT as an important modification-dependent mechanism to assess when carrying out such studies.

In addition, we note limitations of the findings reported here and future studies that may address them. Our conclusion that ac^4^C/hm^5^U suppresses dsRNA during IVT derives from reduced anti-J2 detection, reduced PKR capture, reduced activation of dsRNA-associated inflammatory pathways, and reduced necessity for dsRNA removal. While parsimonious, our data do not rule out intrinsic impacts of dual ac^4^C/hm^5^U modification on the protein production and immune signaling trends observed here, or that suppression of anti-J2 detection may correlate with these effects. Supporting this notion, ac^4^C-modified FLuc elicited higher IP-10 levels than dual-modified mRNA under both workflows, despite similarly low J2 signal (Fig. 3B). Antibody-independent dsRNA measurements and additional mechanistic studies will be required to distinguish these effects. Our in vivo analyses examined a single injection route and sequence context. The interplay between modification chemistry and these variables is known to be complex and context-dependent,^34,45-47^ and the rank order of modification architectures could shift with changes to any one of these parameters. Future studies systematically varying these parameters will be helpful in determining the generality of these trends.^48-50^ An unexpected observation was that ac^4^C-modified mRNA produced less luciferase in vivo following cellulose purification, despite no obvious effects on transcript integrity (Fig. S8). Testing these trends across additional purification methods (e.g. HPLC) would help establish whether the differences observed in this study extend across manufacturing workflows. Finally, why the dual-modified ac^4^C/hm^5^U mRNAs examined in this study produced less protein in systems with high expression ceilings (HEK-293T and mouse liver) than singly or unmodified transcripts is currently unknown. Previous studies indicate that ac^4^C and m^1^Ψ can have distinct effects on translation based on their presence in UTRs or coding regions.^34,51^ Moving beyond the uniform introduction of modifications by IVT toward regional strategies that can isolate the effects of specific chemistries at defined positions may offer a useful strategy to optimize dual and single modifications for protein production.^52-54^ Meanwhile, we anticipate homogenous dual-modified mRNAs may find utility in facilitating protein expression from cells with intact innate sensing, where increased protein expression with simpler purification and lower hepatic output could be beneficial.^26,55,56^

Overall, our findings emphasize the ability of nucleobase modifications to influence multiple steps of the synthetic mRNA lifecycle, from enzymatic synthesis to immune recognition to in vivo protein production. The field has converged rapidly on m^1^Ψ as a near-universal solution for mRNA optimization due to its combination of immune evasion and translational enhancement. Our data illustrate the potential to leverage modification chemistry toward distinct goals, including streamlined production and reduced purification burden, suggesting the design space for synthetic mRNA may be broader than current practice reflects. Whether the dual modified architecture reported here proves advantageous will ultimately depend on clinical outcomes, which will be reported in due course.

## Acknowledgements

The authors thank Joseph Kalen, Nimit Patel, and Lai Thang (Small Animal Imaging Facility) for assistance with imaging studies, Chelsea Sanders, Simone Difillapantonio, and Tamara Morgan (Laboratory Animal Sciences Program) for technical assistance with blood draws, and Yanyu Wang and Jocelyn Bassler (Clinical Support Laboratory) for cytokine analysis and protocols. Portions of Figures 2-5 were generated using image templates from Biorender.com under the institutional license belonging to the National Cancer Institute. This work was supported by the Intramural Research Programs of the National Cancer Institute, Center for Cancer Research ZIA BC011488 (J.L.M.) and the American Lebanese Syrian Associated Charities at St. Jude (ALSAC; J.L.M.). In addition, this project has been funded in part with federal funds from the National Cancer Institute, National Institutes of Health, under contract numbers HHSN261200800001E and HHSN261201500003I. The content of this publication does not necessarily reflect the views or policies of the Department of Health and Human Services, nor does mention of trade names, commercial products, or organizations imply endorsement by the U.S. Government.

## Author contributions

Conceptualization: C.T.T., R.J.M, J.L.M. Methodology: C.T.T., R.J.M, S.T.G., J.L.M. Formal analysis: C.T.T., S.T.G., K.F.S., T.A. Investigation: C.T.T., R.J.M, S.T.G., K.F.S. Resources: N.D., T.A., M.J.S., N.E. Visualization: C.T.T., S.T.G., R.J.M. Writing – Original Draft: C.T.T., J.L.M. Writing – Review & Editing: C.T.T., R.J.M, S.T.G., M.J.S., N.E., J.L.M. Supervision: T.A., M.J.S., J.L.M. Funding acquisition: J.L.M.

