## Supporting Information for "Dual-modified mRNAs with streamlined production and attenuated host response"

*[a]Chemical Biology Laboratory, National Cancer Institute, Frederick, MD 21702, USA, [b]St. Jude Children’s Research Hospital, Department of Chemical Biology and Therapeutics, 262 Danny Thomas Place, Memphis, TN 38105, USA, [c]Helix Nanotechnologies Inc, 5 Channel Center Street, Ste 600, Boston, MA 02210, USA, [d]Protein Characterization Laboratory, Leidos Biomedical Research Inc., Frederick National Laboratory for Cancer Research, Frederick, MD 21702, USA*

*These authors contributed equally.

**To whom correspondence should be addressed: jordan.meier@stjude.org


#### Table of Contents for Supporting Information



| | |
|---|---|
| Supplementary Figures | S1-S9 |
| Materials and Methods | S10-S17 |
| IVT Template Sequences | S18-S20 |
| Supplementary Table Legends | S21 |
| References | S22 |

### Supplementary Figures

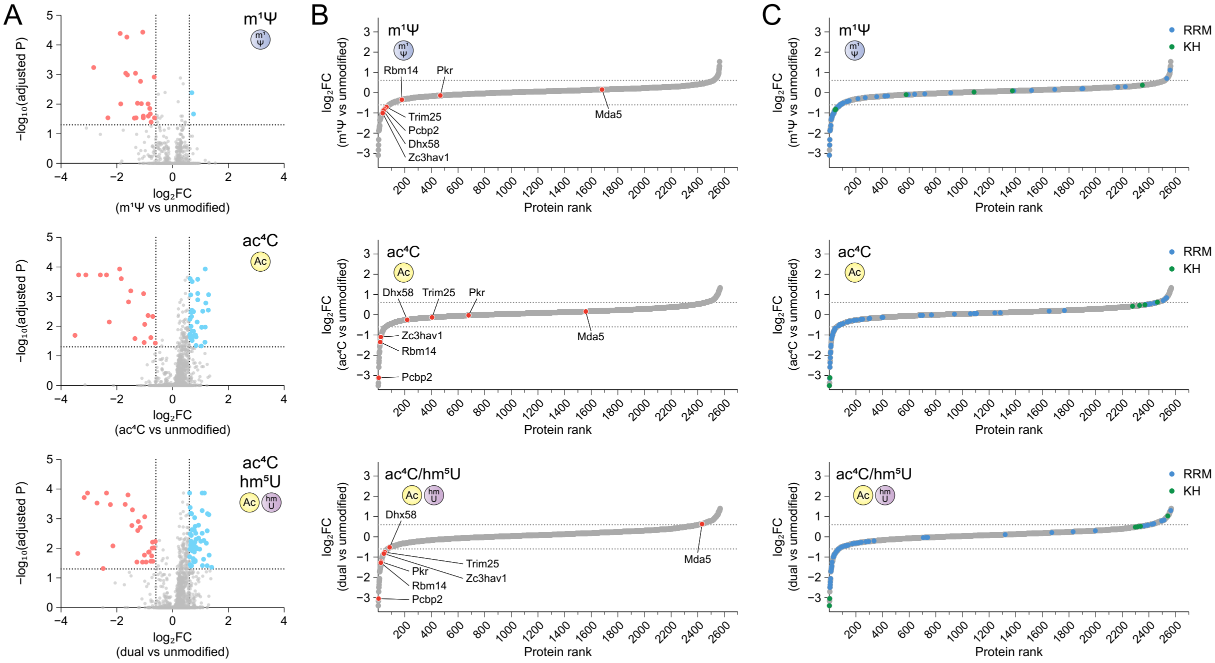


**Figure S1. Modification-dependent changes in RNA–protein interactions.** **(A)** Volcano plots of protein recovery with each modified FLuc mRNA relative to unmodified mRNA. Red and blue points indicate decreased and increased recovery, respectively ($|\log_2$ fold change$| > 0.6$ and adjusted $P < 0.05$). **(B)** Proteins ranked by $\log_2$ fold change with selected innate immune proteins highlighted in red. **(C)** The same comparisons highlighting proteins containing RNA recognition motifs (RRM, blue) or K homology domains (KH, green).

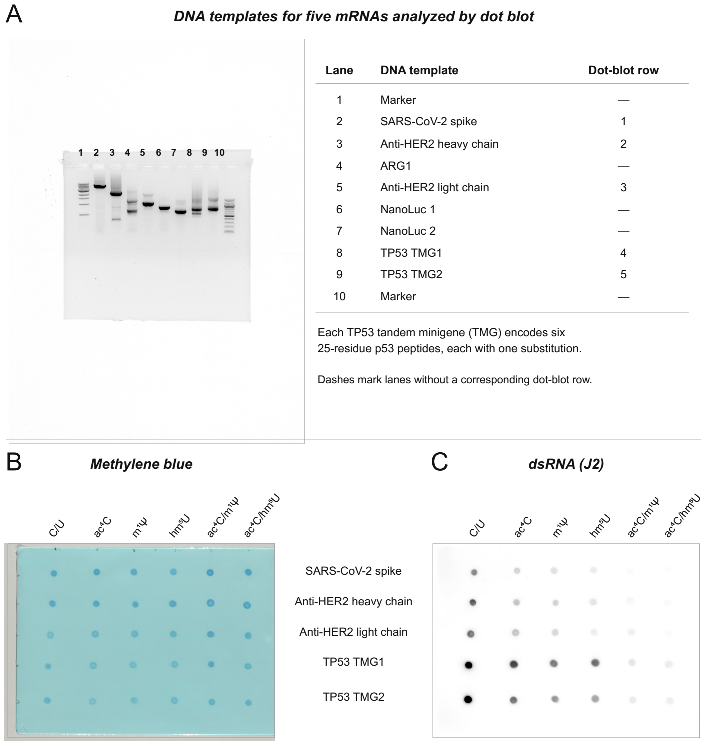


| Lane | DNA template | Dot-blot row |
| --- | --- | --- |
| 1 | Marker | — |
| 2 | SARS-CoV-2 spike | 1 |
| 3 | Anti-HER2 heavy chain | 2 |
| 4 | ARG1 | — |
| 5 | Anti-HER2 light chain | 3 |
| 6 | NanoLuc 1 | — |
| 7 | NanoLuc 2 | — |
| 8 | TP53 TMG1 | 4 |
| 9 | TP53 TMG2 | 5 |
| 10 | Marker | — |

Each TP53 tandem minigene (TMG) encodes six 25-residue p53 peptides, each with one substitution.

Dashes mark lanes without a corresponding dot-blot row.



**Figure S2. Full gel and dot blots for the five mRNAs in Fig. 3C. (A)** Agarose gel of the DNA templates. Lanes 2, 3, 5, 8 and 9 correspond to the five rows in B and C. TP53 TMG1 and TMG2 encode distinct tandem minigenes. **(B)** Methylene blue staining for total RNA (300 ng per spot). **(C)** J2 immunodetection of dsRNA in the corresponding IVT products. Columns indicate nucleotide composition.

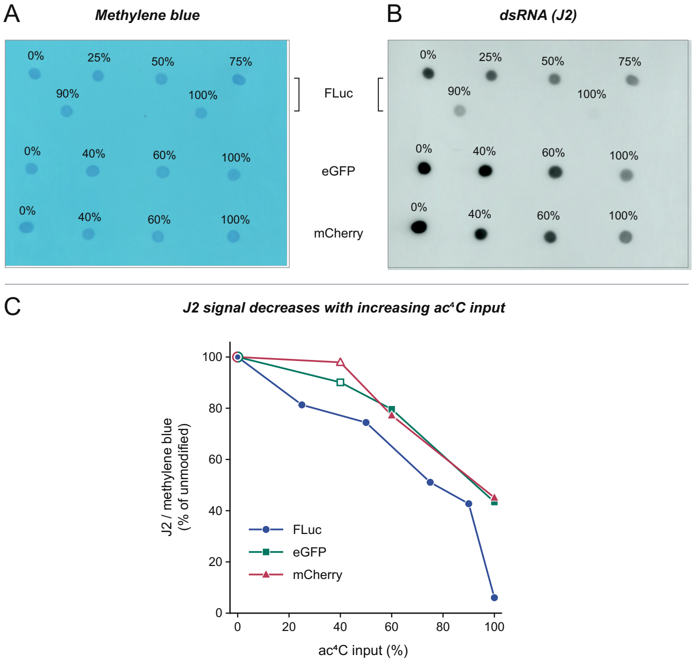


**Figure S3. J2 signal decreases with increasing $ac^4CTP$ input for FLuc, eGFP and mCherry mRNAs.** **(A)** Methylene blue staining for total RNA and **(B)** J2 immunodetection of dsRNA in the complete blots corresponding to Fig. 3D. Percentages denote the fraction of CTP replaced by $ac^4CTP$ during IVT. **(C)** Background-corrected J2 signal was normalized to methylene blue staining using ImageJ and expressed as a percentage of the unmodified control for each reporter. Each point represents one spot. Lines connect measured values. Open symbols indicate saturated pixels in the eGFP and mCherry J2 spots at 0% and 40% $ac^4CTP$.

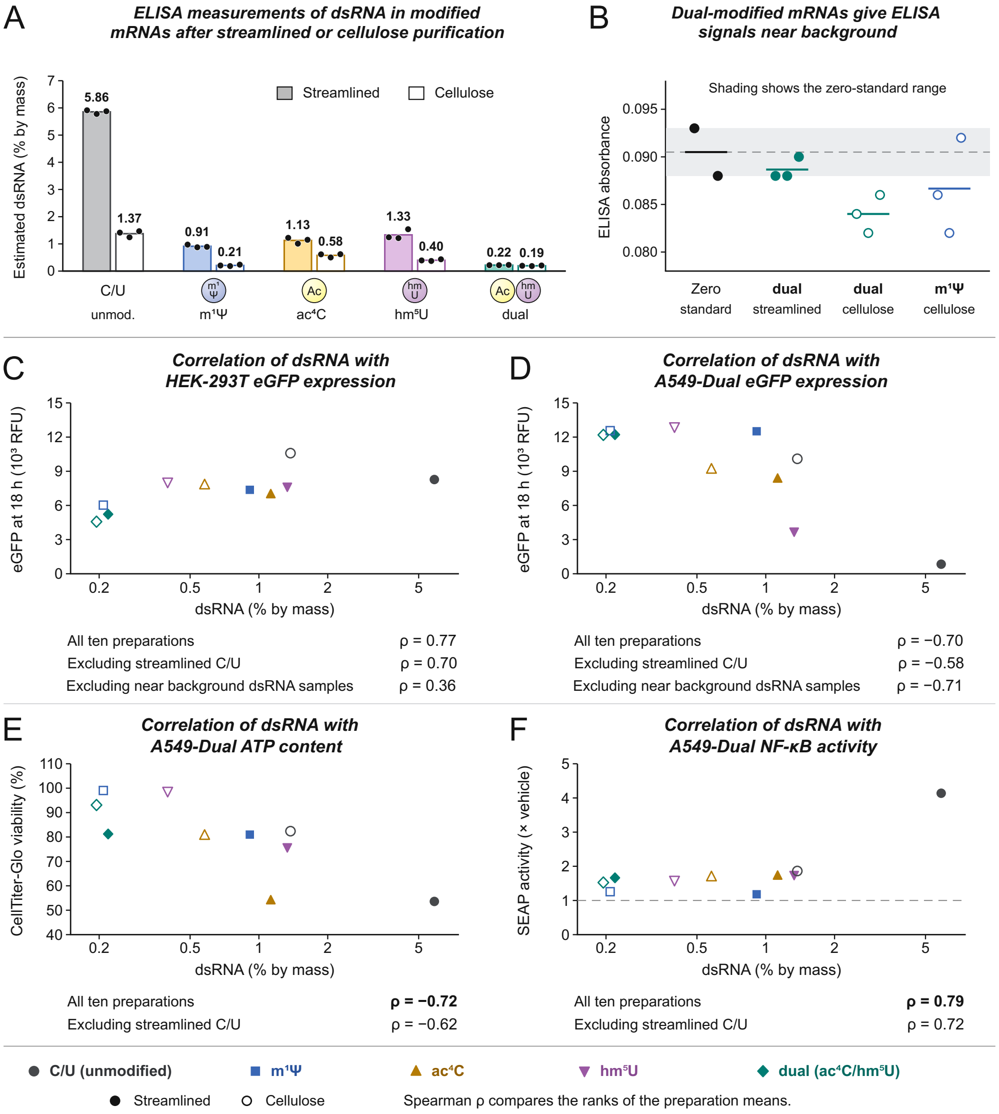


**Figure S4. Measurement of dsRNA content in eGFP mRNAs and correlation with protein production in HEK-293T and A549-Dual cells. (A)** Estimated dsRNA content of the eGFP mRNAs in Fig. 4. Bars show the mean of three ELISA measurements. **(B)** Absorbance of low-signal samples relative to the zero standard. Horizontal lines indicate means. **(C, D)** eGFP fluorescence at 18 h in HEK-293T **(C)** and A549-Dual **(D)** cells. **(E, F)** Cell viability assessed by the ATP-dependent CellTiter-Glo assay **(E)** and NF-κB reporter activity **(F)** in A549-Dual cells. Each point in C–F represents one preparation at 50 ng per well.

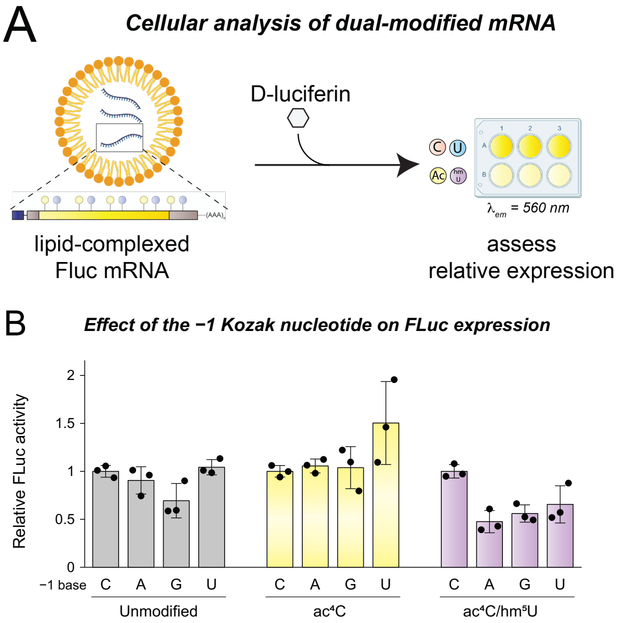


**Figure S5. Effect of the −1 Kozak nucleotide on FLuc expression.** **(A)** Schematic of the cellular FLuc assay in HEK-293T cells. **(B)** FLuc activity for each −1 nucleotide was normalized to the mean activity of the −1 C construct with the same modification chemistry. Points represent individual wells. Bars show mean ± SD of three wells. The same unmodified and $ac^4C/hm^5U$ −1 C control is also used in Fig. S6A.

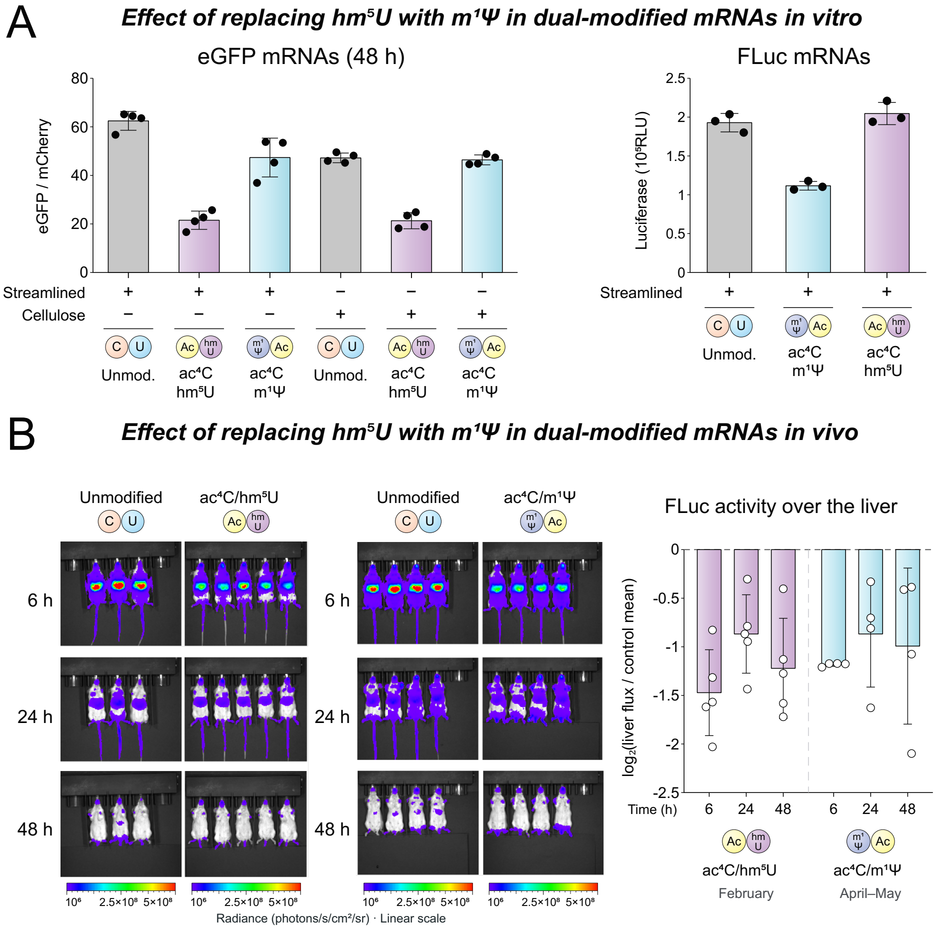


**Figure S6. Effects of replacing $hm^5U$ with $m^1Ψ$ in $ac^4C$-containing mRNAs. (A)** eGFP fluorescence relative to mCherry at 48 h and FLuc activity at 24 h in HEK-293T cells. Replacing $hm^5U$ with $m^1Ψ$ increased relative eGFP expression but reduced FLuc activity. Points represent four eGFP measurements or three FLuc wells per condition. **(B)** Liver bioluminescence at 6, 24 and 48 h following administration of 10 µg of FLuc mRNA. Each mouse’s liver flux is expressed as a $log_2$ ratio to the mean of its time-matched unmodified controls. The $ac^4C/hm^5U$ and $ac^4C/m^1Ψ$ groups comprised five and four mice, respectively. Native linear radiance scales appear below each column. Bars show mean ± SD.

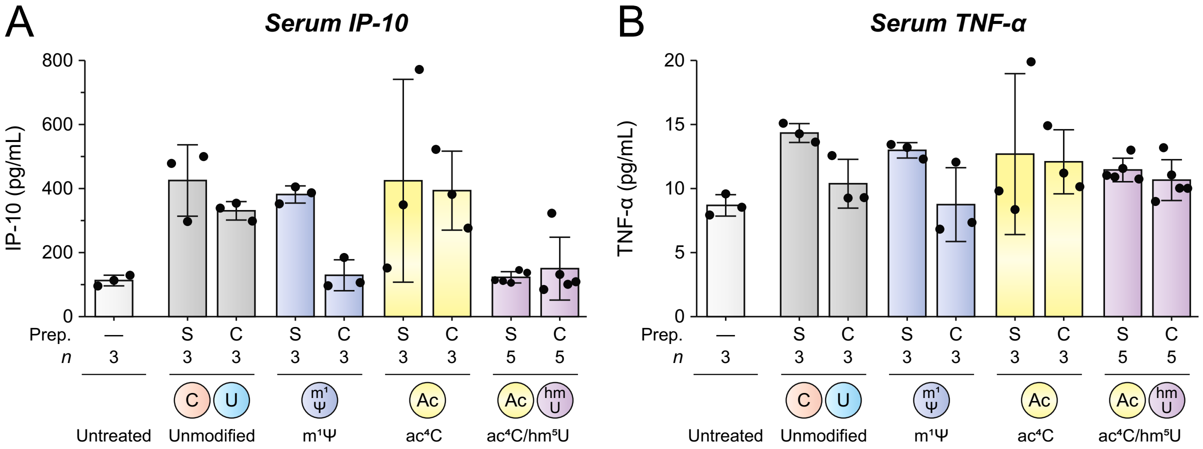


**Figure S7. Serum cytokines following administration of FLuc mRNA LNPs. (A)** IP-10 (CXCL10) and **(B)** TNF-α were measured in serum from untreated mice and mice receiving LNPs containing streamlined (S) or cellulose-purified (C) FLuc mRNA (10 μg, 48 h). Points represent individual measurements. Bars show mean ± SD. The number of measurements (*n*) is indicated below each bar.

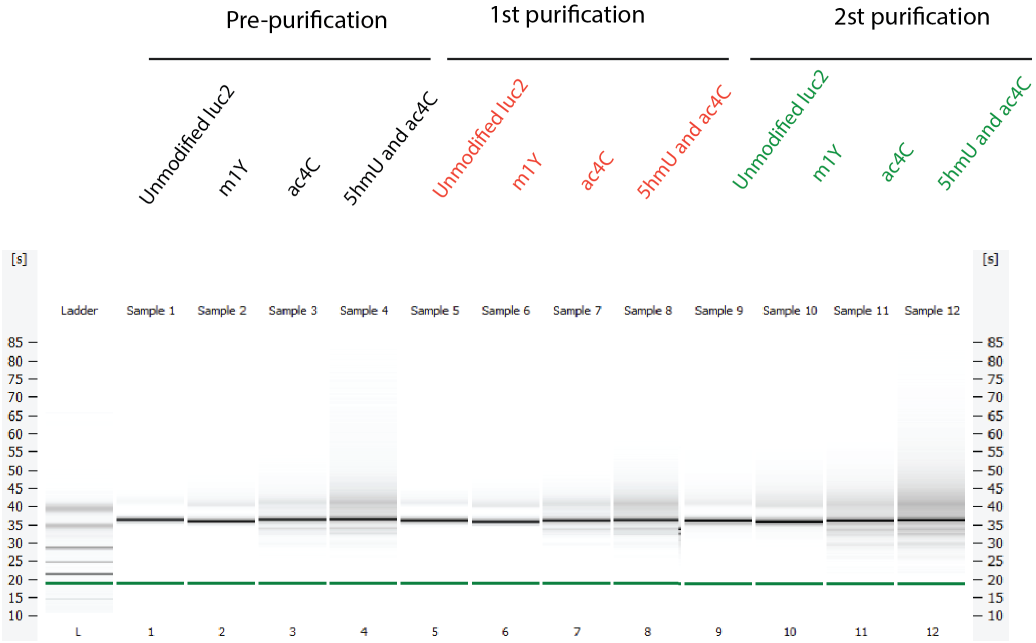


**Figure S8. Bioanalyzer profiles of FLuc mRNA before and after cellulose purification.** Unmodified, $m^1\Psi$, $ac^4C$ and $ac^4C/hm^5U$ FLuc mRNAs are shown before purification (lanes 1–4), after one cellulose pass (lanes 5–8) and after two passes (lanes 9–12), in the same order within each group. The RNA ladder is at left. Migration time is shown in seconds.

### Materials and Methods

#### *Cell lines*

HEK-293T and A549 cells (ATCC) were maintained in Dulbecco’s modified Eagle medium (DMEM) with 2 mM glutamine and 10% fetal bovine serum (FBS). A549-Dual cells (InvivoGen, a549-nfis) were maintained in DMEM with 2 mM glutamine, 10% heat-inactivated FBS, 10 µg/mL blasticidin and 100 µg/mL zeocin. Cells were cultured at 37 °C in 5% $CO_2$ and used before passage 20.

#### *Preparation of DNA templates*

The firefly luciferase (FLuc) coding sequence (luc2, GenBank AY738222) and flanking untranslated regions (UTRs) were amplified from pCM360 using Fluc2_fwd and Fluc2_rev. Reactions (50 µL) contained 10 ng plasmid, 0.25 µM of each primer, 250 µM of each dNTP, 1× Herculase II buffer and 1 µL Herculase II polymerase. Primers were annealed at 70 °C. The gel-purified product was amplified with T7-AG_fwd and 120A_rev to append the T7 promoter for CleanCap AG (5′-TAATACGACTCACTATAAGG-3′) and the poly(A) tract. The second reaction used 10 ng template, 0.25 µM of each primer, 250 µM of each dNTP and 1 µL Herculase II polymerase with annealing at 50 °C. Products were purified with the NucleoSpin Gel and PCR Clean-up Kit (Macherey-Nagel). The eGFP and mCherry templates were obtained as gBlocks (IDT). The T7-AG promoter and poly(A) tract were appended by PCR using Q5 Hot Start High-Fidelity DNA Polymerase (New England Biolabs). All products were gel purified. Template lengths and GC contents are listed in Table S2.

#### *In vitro transcription*

The mRNAs used in Figs. 3, S2, S3, S5 and S7A were transcribed in house. Except for the reporter titration in Fig. S3, in-house IVT reactions (20 µL) contained 200 ng of linearized DNA template, 7.5 mM NTPs, 7.5 mM CleanCap AG (N-7113, TriLink Biotechnologies), 20 mM $MgCl_2$, 1× HiScribe transcription buffer and 0.2 U/µL of HiScribe T7 polymerase mix (E5510S, New England Biolabs). For modified transcripts, $ac^4CTP$ replaced CTP and $m^1\Psi TP$ or $hm^5UTP$ replaced UTP as indicated. Unless otherwise noted, reactions were incubated at 37 °C for 1 h. Template DNA was removed by treatment with TURBO DNase (AM22039, Thermo Fisher Scientific) at 37 °C for 30 min. RNA was purified with the Monarch RNA Cleanup Kit (T2050L, New England Biolabs), eluted in nuclease-free water and stored at −20 °C. RNA concentration and purity were assessed with a NanoDrop 2000 spectrophotometer and Qubit BR assays (Q33224, Thermo Fisher Scientific). Integrity was assessed by Bioanalyzer. In the reporter titration (Figs. 3D and S3), the fraction of $ac^4CTP$ in the combined CTP and $ac^4CTP$ input was varied. These 10 µL reactions were incubated for 90 min at 37 °C. Percentages refer to input composition. Incorporation into RNA was not measured.

The FLuc pulldown probes (Figs. 2 and S1), eGFP mRNAs (Figs. 4 and S4) and FLuc mRNAs used in mice (Figs. 5, S6, S7B and S8) were prepared by Helix Nanotechnologies Inc. For the eGFP and in vivo FLuc preparations, transcription was performed in 20 µL reactions using the HiScribe T7 High Yield RNA Synthesis Kit (E5510S, New England Biolabs). Each reaction contained 200 ng linear DNA template, 7.5 mM of each NTP, 7.5 mM CleanCap AG (N-7113, TriLink Biotechnologies) for co-transcriptional Cap 1 addition, 20 mM $MgCl_2$, 1× HiScribe transcription buffer and 2 µL of HiScribe T7 High Yield RNA Polymerase Mix. For $ac^4C$-containing transcripts, $ac^4CTP$ (Helix Nanotechnologies) replaced CTP. For $m^1\Psi$- or $hm^5U$-containing transcripts, $m^1\Psi TP$ (N-1081, TriLink Biotechnologies) or $hm^5UTP$ (Helix Nanotechnologies), respectively, replaced UTP. Transcription proceeded at 37 °C for 3 h. Reactions were treated with RNase-free DNase I and high-concentration calf intestinal alkaline phosphatase (CIAP, Promega) at 37 °C for 5 min. RNA was purified with Dynabeads Carboxylic Acid for RNA Purification (Thermo Fisher Scientific) according to the manufacturer’s instructions and eluted in nuclease-free water. Concentration was assessed using a NanoDrop OneC spectrophotometer and purity by capillary electrophoresis on a BioPhase 8800.

##### *Cellulose chromatography to remove dsRNA*

Cellulose chromatography was performed as described previously.[1] Cellulose fibers (C6288, Sigma-Aldrich) were suspended at 0.2 g/mL in chromatography buffer (10 mM HEPES, pH 7.2, 0.1 mM EDTA, 125 mM NaCl and 16% v/v ethanol) and shaken for 10 min. The slurry (700 µL) was loaded into NucleoSpin Filters (Macherey-Nagel) and centrifuged at 14,000 × g for 60 s.

IVT mRNA (100–500 µg) in 500 µL of chromatography buffer was added to the column and incubated with vigorous shaking for 30 min at room temperature. Following centrifugation at 14,000 × g for 60 s, purified mRNA was collected from the flow-through. Where indicated, a second purification cycle was performed. Purified mRNA was precipitated by adding 0.1 volumes of 3 M sodium acetate (pH 5.5) and 1 volume of isopropanol, collected by centrifugation at 21,000 × g for 30 min, and resuspended in nuclease-free water.

##### ***dsRNA dot blot***

Dot blots were performed as described previously.[2] RNA was spotted onto Amersham Hybond-N+ membranes (RPN119B, Cytiva) and crosslinked twice at 254 nm (150 $mJ/cm^2$ per exposure, Stratalinker 2400, Stratagene). Membranes were blocked for 1 h at room temperature with 5% nonfat milk in TBST (37 mM NaCl, 20 mM Tris, 0.1% Tween-20, pH 7.6) and incubated overnight at 4 °C with anti-dsRNA antibody rJ2 (1:500, mAbE1134, Millipore) in blocking buffer. Membranes were washed three times with TBST and incubated for 1 h with HRP-conjugated anti-mouse IgG (1:10,000, 7076S, Cell Signaling Technology). After four washes with TBST, signal was detected with SuperSignal ELISA Femto Maximum Sensitivity Substrate (37074, Thermo Fisher Scientific).

##### ***Assessing dsRNA content across multiple IVT-produced transcripts***

The five templates encoded SARS-CoV-2 spike, anti-HER2 heavy and light chains, and TP53 tandem minigenes TMG1 and TMG2 (Table S2). Templates were amplified with Q5 Hot Start High-Fidelity DNA Polymerase (M0493S, New England Biolabs). The six nucleotide compositions were C/U, $ac^4C$/U, C/$m^1\Psi$, C/$hm^5U$, $ac^4C$/$m^1\Psi$ and $ac^4C$/$hm^5U$ (Figs. 3C and S2). Transcription, DNase treatment and column purification were performed as described for in-house mRNA synthesis. Each dot contained 300 ng of RNA. For Fig. S3, the difference between local background and pixel intensity was integrated within a 32-pixel radius of each spot (Image J). Background was the median intensity in a concentric ring with inner and outer radii of 42 and 58 pixels. Each J2 signal was divided by the corresponding methylene blue signal. The ratio was normalized to the unmodified control for that reporter.

##### ***dsRNA depletion and desthiobiotinylation of mRNA probes***

For proteomic pulldowns (Figs. 2 and S1), unmodified, $m^1\Psi$, $ac^4C$ and $ac^4C$/$hm^5U$ FLuc mRNAs were synthesized by Helix Nanotechnologies with co-transcriptional Cap 1 addition using CleanCap AG. The probes were then purified in house by cellulose chromatography. Purified mRNAs were desthiobiotinylated at their 3′ ends using the Pierce RNA 3′ End Desthiobiotinylation Kit (20163, Thermo Fisher Scientific) according to the manufacturer’s instructions. Approximately 100 pmol of each mRNA was denatured at 85 °C for 3–5 min and immediately transferred to ice. Two parallel ligation reactions were set up per mRNA, each containing 50 pmol of mRNA in a 30 µL reaction with 1× RNA ligase reaction buffer, 1 nmol biotinylated cytidine bisphosphate (pCp-biotin), 40 U T4 RNA ligase, 40 U RNase inhibitor, and 15% PEG in nuclease-free water. Ligation reactions were incubated overnight at 16 °C, after which the duplicate reactions were pooled and the desthiobiotinylated mRNAs were purified using the Monarch spin RNA Cleanup Kit (T2050, New England Biolabs).

##### ***RNA–protein pulldown***

Whole-cell lysates were prepared from RAW 264.7 mouse macrophages by resuspending cell pellets in ice-cold 1× PBS supplemented with an EDTA-free protease inhibitor cocktail (5871, Cell Signaling Technology). Cells were lysed by sonication using a QSonica Q500 sonicator (20% amplitude, five 3 s pulses separated by 30 s on ice). Lysates were clarified by centrifugation at 20,817 × g for 30 min at 4 °C and protein concentration was determined using a Qubit 4.0 Fluorometer with the Qubit Protein Assay Kit (Q33211, Thermo Fisher Scientific). Lysates were diluted to 3 mg/mL in lysis buffer and stored at −80 °C until use. RNA–protein pulldown assays were performed using the Pierce Magnetic RNA-Protein Pull-Down Kit (20164, Thermo Fisher Scientific) following the manufacturer’s instructions. Magnetic streptavidin beads (25 µL per reaction) were washed twice with 20 mM Tris–HCl (pH 7.5). Beads were then resuspended in 1× RNA capture buffer (20 mM Tris–HCl pH 7.5, 1 M NaCl, 1 mM EDTA) supplemented with 0.8 U/µL RNasin and incubated at room temperature for 30 min. After removing the supernatant, beads were pre-blocked with 100 pmol yeast $tRNA^{Phe}$ at 4 °C for approximately 16 h with rotation.

Prior to the pulldown, desthiobiotinylated FLuc mRNAs and cell lysates were thawed on ice. Concurrently, lysates were pre-cleared of non-specific RNA-binding proteins by incubating 300 µg of lysate with 1× protein–RNA binding buffer, 30 µL of 50% glycerol, 100 pmol yeast $tRNA^{Phe}$, and 0.4 U/µL RNasin in a total volume of 100 µL and rotating at 4 °C for 2 h. Following bead pre-blocking, the supernatant was discarded and 22 pmol of desthiobiotinylated RNA in 1× RNA capture buffer was added to the beads and incubated for 30 min at room temperature with gentle agitation. Beads were then washed twice with 20 mM Tris–HCl (pH 7.5) and once with 1× protein–RNA binding buffer (0.2 M Tris–HCl pH 7.5, 0.5 M NaCl, 20 mM $MgCl_2$, 1% Tween-20). The pre-cleared lysate was then added to the beads and incubated for 1 h at 4 °C with rotation. Control reactions were performed in parallel using beads with no bound RNA. All pulldown reactions were performed in triplicate. After protein capture, beads were washed three times with wash buffer (20 mM Tris–HCl pH 7.5, 10 mM NaCl, 1% Tween-20) and exchanged into 50 mM HEPES-KOH (pH 7.5) for downstream proteomic analysis.

##### ***On-bead digestion and TMTpro labeling***

Bead-bound proteins were digested in 200 µL of a 1:1:1:1 mixture of 100 mM HEPES and the lysis, reduction and alkylation solutions from the EasyPep MS Sample Prep Kit (A40006, Thermo Fisher Scientific). Each sample contained 2.5 µg of trypsin/Lys-C (A40007). Samples were shaken at 1,000 rpm overnight at 37 °C in the dark. Aliquots (150 µL) were incubated with 10 µL of TMTpro reagent (5 µg/µL, A52045) for 1 h at 25 °C with shaking. Labeling was quenched with 50 µL of 5% hydroxylamine and 20% formic acid for 15 min. Samples were pooled, purified on EasyPep mini columns and dried under vacuum.

### ***LC–MS/MS***

Peptides were dissolved in 50 µL of 0.1% formic acid. Duplicate 5 µL injections were analyzed on a Dionex UltiMate 3000 RSLC coupled to an Orbitrap Eclipse Tribrid mass spectrometer (Thermo Fisher Scientific). Solvents A and B contained 0.1% formic acid in water and 80% acetonitrile, respectively. Peptides were loaded onto an Acclaim PepMap 100 C18 trap (3 µm, 75 µm × 2 cm, 164535) at 7 µL/min in solvent A for 6 min. The loading flow was reduced to 2 µL/min when the trap was connected to the EASY-Spray C18 analytical column (2 µm, 75 µm × 25 cm, ES902). Peptides were eluted at 300 nL/min with linear gradients of 5–7% B over 1 min, 7–30% B over 134 min, 30–50% B over 35 min and 50–95% B over 4 min. The column was held at 95% B for 7 min and re-equilibrated at 5% B for 17 min. TopSpeed acquisition used four high-field asymmetric waveform ion mobility spectrometry (FAIMS) compensation voltages per 3 s cycle (0.75 s each). Voltages were −45, −55, −65 and −75 V for the first injection and −50, −60, −70 and −80 V for the second. The spray voltage was 2,200 V and the ion transfer temperature was 300 °C. Orbitrap MS1 scans covered m/z 350–1,600 at a resolution of 120,000 with an automatic gain control (AGC) target of $4 \times 10^5$ ions and a maximum injection time of 50 ms. TurboTMT MS2 spectra were acquired at a resolution of 15,000 with an AGC target of $1.25 \times 10^5$ ions and a maximum injection time of 22 ms. Precursors with charge states of 2–6 and intensities of at least $2.5 \times 10^4$ were isolated in a 0.4 Da window and fragmented by higher-energy collisional dissociation at 38% energy. Advanced peak determination, monoisotopic precursor selection and EASY-IC internal calibration were enabled. Precursors were excluded for 15 s after one selection.

##### ***Proteomic analysis***

The two injections were processed as fractions in Proteome Discoverer 2.4. Sequest searches against the UniProt mouse database (May 2023) specified fully tryptic peptides of 6–40 residues with up to two missed cleavages. Precursor and fragment mass tolerances were 10 ppm and 0.02 Da, respectively. Methionine oxidation (+15.995 Da) was variable. Cysteine carbamidomethylation (+57.021 Da) and lysine TMTpro labeling (+304.207 Da) were fixed. False discovery rates were estimated with Percolator. Reporter ions were quantified with Reporter Ion Quantifier and normalized to the total peptide intensity in each channel. Triplicate channels were assigned to unmodified RNA (126–127C), $m^1\Psi$ (128N–129N), $ac^4C$ (129C–130C), $ac^4C/hm^5U$ (131N–132N) and lysate only (132C–133C). For Figs. 2 and S1, protein recovery was expressed as the reported $\log_2$ fold change relative to the unmodified probe, without subtraction of the lysate-only control. Proteins with valid ratios for all three probes were included in Fig. 2E,F. Decreased recovery in Fig. 2F was defined as a $\log_2$ fold change $\leq -1$. The mass spectrometry proteomics data have been deposited to the ProteomeXchange Consortium via the PRIDE partner repository with the dataset identifier PXD077777.

##### ***HEK-293T expression assays***

HEK-293T cells were seeded in 96-well plates at 30,000 cells per well in DMEM without phenol red or antibiotics 24 h before transfection. Lipofectamine MessengerMAX (0.3 µL per well, LMRNA001, Thermo Fisher Scientific) was diluted in 4.7 µL of Opti-MEM and incubated for 10 min. FLuc mRNA (100 ng in 5 µL of Opti-MEM) was mixed with the diluted reagent for 5 min at room temperature and added to the cells. For lipid nanoparticle (LNP) transfections, 100 ng of encapsulated FLuc mRNA was added per well. FLuc activity was measured at 24 h with the Steady-Glo Luciferase Assay System (Promega). For Fig. S5B, activity in each well was divided by the mean activity of the −1 C variant of the same chemistry. For Fig. S7A, cells were cotransfected with 50 ng each of eGFP and unmodified mCherry mRNA in 5 µL of Opti-MEM using MessengerMAX as above. Fluorescence was measured using a Cytation 5 imaging system (BioTek, Gen5 software v3.14). Excitation and emission wavelengths were 488 and 507 nm for eGFP and 587 and 610 nm for mCherry, respectively. The ratio of eGFP to mCherry fluorescence was determined at 48 h.

##### ***A549-Dual reporter assays***

A549-Dual cells (InvivoGen) express secreted embryonic alkaline phosphatase (SEAP) under the control of NF-κB and Lucia luciferase under the control of five interferon-stimulated response elements. mRNAs were complexed with Lipofectamine MessengerMAX (Thermo Fisher Scientific) at 1 µg of mRNA per 3 µL of reagent. Approximately 50,000 A549-Dual cells in 180 µL were added per well. Plates were incubated at 37 °C and 5% $CO_2$. The experiments in Fig. 4 used 50 ng of mRNA per well. The 100 ng series was analyzed separately. To assess NF-κB activation, 20 µL of supernatant collected at 24 h was transferred to 180 µL of QUANTI-Blue solution. Recombinant TNF-α and vehicle (endotoxin-free water) served as controls. Following incubation for 24 h at 37 °C, absorbance at 630 nm was divided by the mean of the two vehicle wells on the same plate (Fig. 4F).

##### ***eGFP expression, dsRNA content and cellular ATP***

For Fig. 4B–E, eGFP fluorescence was measured at 12 min intervals through 18 h after transfection with 50 ng of mRNA per well. At each time point, two HEK-293T measurements or three A549-Dual measurements were averaged. Individual 18 h values are shown in Fig. 4D,E. For A549-Dual cells, each time course was expressed as the change from its initial fluorescence. Fluorescence was reported in thousands of relative fluorescence units without further normalization to ATP or mCherry. For Fig. S4, dsRNA was measured by ELISA in triplicate for each eGFP mRNA preparation. A zero standard and a threefold dilution series (0.041–30 ng/mL dsRNA) were measured in duplicate. Concentrations were interpolated by linear regression with a fitted intercept ($R^2 = 0.970$) and expressed as a percentage of total RNA mass. Low-signal samples were also compared with the zero standard. Cell viability in A549-Dual cells was assessed by measuring ATP using CellTiter-Glo. Spearman correlations were calculated across the ten preparation means at 50 ng per well and after exclusion of streamlined unmodified mRNA or three preparations with ELISA signals near background (cellulose-purified $m^1\Psi$ and both $ac^4C/hm^5U$ preparations; Table S3).

##### ***Lipid nanoparticle formulation***

LNPs were prepared using the GenVoy-ILM kit and an Ignite NxGen microfluidic mixer (Precision NanoSystems). The GenVoy-ILM lipid mixture was diluted to 12.5 mM in anhydrous ethanol and combined with mRNA in PNI formulation buffer (Precision NanoSystems) at an N:P ratio of 5:1 and a flow rate ratio of 3:1. LNPs were immediately diluted 1:30 in phosphate-buffered saline (PBS, pH 7.4), concentrated using Amicon Ultra centrifugal filters (30 kDa molecular weight cutoff, MilliporeSigma) and adjusted to the target concentration with PBS. Particle size and polydispersity index (PDI) were measured by dynamic light scattering. Encapsulation efficiency was determined with the Quant-iT RiboGreen RNA Assay (Thermo Fisher Scientific). Formulations used in vivo had an encapsulation efficiency ≥85%, a PDI <0.2 and a Z-average diameter of 80–120 nm. LNPs were stored at 4 °C and used within 7 days of preparation.

##### *Animal studies*

Animal studies were performed in accordance with the guidelines of the Animal Care and Use Committee at the Frederick National Laboratory for Cancer Research (Frederick, MD, ASP 20-110-B, IBC 2024-20-A3). The facility is accredited by AAALAC International and follows the Public Health Service Policy on Humane Care and Use of Laboratory Animals. Animal care conformed to the *Guide for the Care and Use of Laboratory Animals* (National Research Council, 2011, National Academies Press, Washington, DC). Female BALB/c mice received LNPs containing FLuc mRNA by tail-vein injection. The same mice were imaged at 6, 24 and 48 h after administration. Blood was collected by terminal cardiac puncture under isoflurane anesthesia at 48 h post-injection into BD Microtainer™ Capillary Blood Collector serum separator tubes (Fisher Scientific). Cohorts, group sizes, doses and controls are listed in Table S4.

##### *In vivo bioluminescence imaging*

Bioluminescence was measured with an IVIS Spectrum imager (PerkinElmer, Waltham, MA) as described previously.[3] D-luciferin (150 mg/kg in 0.1 mL per mouse) was administered intraperitoneally in BLI-3, BLI-4 and BLI-6. Among the BLI animals shown, D-luciferin was administered intravenously except in mouse 32 at 24 h and mouse 33 at 48 h (both in the 10 µg $m^1\Psi$ group). The imaging window of 9–12 min after D-luciferin administration was established in mice receiving 5 µg of mRNA by imaging every 2 min for 22 min. Two-dimensional images were acquired with excitation blocked, an open emission filter and exposures of 1–120 s. Total photon flux (photons/s) was measured within a rectangular region of interest (ROI) over the liver of each mouse. For Figs. 5E and S7B, liver flux for each mouse was divided by the mean of the unmodified controls from the same cohort, preparation set and time point, then $\log_2$-transformed. For Fig. 5F, each control-normalized streamlined value was divided on the linear scale by the corresponding mean for cellulose-purified mRNA. The cellulose dose series in Fig. 5G was measured within one cohort and the streamlined series across two cohorts.

##### ***Serum cytokine measurements***

Mouse serum samples were analyzed for levels of IP-10 and TNF-α using the Meso Scale Discovery U-Plex platform (Meso Scale Diagnostics, Rockville, MD, USA). For this specific electrochemiluminescent (ECL) ELISA, each well of a 96-well plate consists of individual spots coated with antibodies to mouse IP-10 and TNF-α. Samples and standards were incubated in the wells, allowing the targeted analytes to bind and become immobilized on the plate. Following a wash, the wells were then incubated with detection antibodies that are conjugated to an electrochemiluminescent label. After a final wash, the plate was read on a MESO QuickPlex SQ 120 instrument which applies voltage to the wells, causing the labeled antibodies to emit light. The instrument measures the intensity of emitted light and calculates the analyte levels in each sample based on the standard wells..

### IVT Template Sequences

The reporter templates contained *Xenopus laevis* β-globin-derived UTRs.[4] The −1 Kozak variants in Fig. S5 differ at the nucleotide immediately preceding the start codon.[5]

T7 promoter · 5′ UTR · Kozak sequence and coding region (lowercase) · 3′ UTR · poly(A) tract

#### ***FLuc (Fluc2)***

TAATACGACTCACTATAAGGCTTGTTCTTTTTGCAGAAGCTCAGAATAAACGCTCAACTTTGgccaccatggaagatg
ccaaaaacattaagaagggcccagcgccattctacccactcgaagacgggaccgccggcgagcagctgcacaaagccatgaagcgctacgccctggtgcccggcaccatcg
cctttaccgacgcacatatcgaggtggacattacctacgccgagtacttcgagatgagcgttcggctggcagaagctatgaagcgctatgggctgaatacaaaccatcggatcgtg
gtgtgcagcgagaatagcttgcagttcttcatgcccgtgttgggtgccctgttcatcggtgtggctgtggccccagctaacgacatctacaacgagcgcgagctgctgaacagcat
gggcatcagccagcccaccgtcgtattcgtgagcaagaaagggctgcaaaagatcctcaacgtgcaaaagaagctaccgatcatacaaaagatcatcatcatggatagcaagac
cgactaccagggcttccaaagcatgtacaccttcgtgacttcccatttgccacccggcttcaacgagtacgacttcgtgcccgagagcttcgaccgggacaaaaccatcgccctga
tcatgaacagtagtggcagtaccggattgcccaagggcgtagccctaccgcaccgcaccgcttgtgtccgattcagtcatgcccgcgaccccatcttcggcaaccagatcatccc
cgacaccgctatcctcagcgtggtgccatttcaccacggcttcggcatgttcaccacgctgggctacttgatctgcggctttcgggtcgtgctcatgtaccgcttcgaggaggagcta
ttcttgcgcagcttgcaagactataagattcaatctgccctgctggtgcccacactatttagcttcttcgctaagagcactctcatcgacaagtacgacctaagcaacttgcacgagatc
gccagcggcggggcgccgctcagcaaggaggtaggtgaggccgtggccaaacgcttccacctaccaggcatccgccagggctacggcctgacagaaacaaccagcgccat
tctgatcacccccgaaggggacgacaagcctggcgcagtaggcaaggtggtgcccttcttcgaggctaaggtggtggacttggacaccggtaagacactgggtgtgaaccagc
gcggcgagctgtgcgtccgtggccccatgatcatgagcggctacgttaacaaccccgaggctacaaacgctctcatcgacaaggacggctggctgcacagcggcgacatcgcc
tactgggacgaggacgagcacttcttcatcgtggaccggctgaagagcctgatcaaatacaagggctaccaggtagccccagccgaactggagagcatcctgctgcaacaccc
caacatcttcgacgccggggtcgccggcctgcccgacgacgatgccggcgagctgcccgccgcagtcgtcgtgctggaacacggtaaaaccatgaccgagaaggagatcgt
ggactatgtggccagccaggttacaaccgccaagaagctgcgcggtggtgttgtgttcgtggacgaggtgcctaaaggactgaccggcaagttggacgcccgcaagatccgcg
agattctcattaaggccaagaagggcggcaagatcgccgtgtaaTGATAGACCAGCCTCAAGAACACCCGAATGGAGTCTCTAAGCTA
CATAATACCAACTTACACTTTACAAAATGTTGTCCCCCAAAATGTAGCCATTCGTATCTGCTCCTAATAAAA
AGAAAGTTTCTTCACATTCTAAAAAAAAAAAAAAAAAAAAAAAAAAAAAAAAAAAAAAAAAAAAAAAAA
AAAAAAAAAAAAAAAAAAAAAAAAAAAAAAAAAAAAAAAAAAAAAAAAAAAAAAAAAAAAAAAAAAAA
AAA

#### ***eGFP***

TAATACGACTCACTATAAGGCTTGTTCTTTTTGCAGAAGCTCAGAATAAACGCTCAACTTTgccaccatggtgagcaag
ggcgaggagctgttcaccggggtggtgcccatcctggtcgagctggacggcgacgtaaacggccacaagttcagcgtgtctggcgagggcgagggcgatgccacctacggc
aagctgaccctgaagttcatctgcaccaccggcaagctgcccgtgccctggcccaccctcgtgaccaccctgacctacggcgtgcagtgcttcagccgctaccccgaccacatg
aagcagcacgacttcttcaagtccgccatgcccgaaggctacgtccaggagcgcaccatcttcttcaaggacgacggcaactacaagacccgcgccgaggtgaagttcgaggg
cgacaccctggtgaaccgcatcgagctgaagggcatcgacttcaaggaggacggcaacatcctggggcacaagctggagtacaactacaacagccacaacgtctatatcatgg
ccgacaagcagaagaacggcatcaaggcgaacttcaagatccgccacaacatcgaggacggcagcgtgcagctcgccgaccactaccagcagaacacccccatcggcgac
ggccccgtgctgctgcccgacaaccactacctgagcacccagtccgccctgagcaaagaccccaacgagaagcgcgatcacatggtcctgctggagttcgtgaccgccgccg
ggatcactctcggcatggacgagctgtacaagtaaTGATAGACCAGCCTCAAGAACACCCGAATGGAGTCTCTAAGCTACATAAT
ACCAACTTACACTTTACAAAATGTTGTCCCCCAAAATGTAGCCATTCGTATCTGCTCCTAATAAAAAGAAAG
TTTCTTCACATTCTAAAAAAAAAAAAAAAAAAAAAAAAAAAAAAAAAAAAAAAAAAAAAAAAAAAAAAA
AAAAAAAAAAAAAAAAAAAAAAAAAAAAAAAAAAAAAAAAAAAAAAAAAAAAAAAAAAAAAAAAA

#### ***mCherry***

TAATACGACTCACTATAAGGCTTGTTCTTTTTGCAGAAGCTCAGAATAAACGCTCAACTTTGgccaccatggtgagca
agggcgaggaggataacatggccatcatcaaggagttcatgcgcttcaaggtgcacatggagggctccgtgaacggccacgagttcgagatcgagggcgagggcgagggcc
gcccctacgagggcacccagaccgccaagctgaaggtgaccaagggtggccccctgcccttcgcctgggacatcctgtcccctcagttcatgtacggctccaaggcctacgtga
agcaccccgccgacatccccgactacttgaagctgtccttccccgagggcttcaagtgggagcgcgtgatgaacttcgaggacggcggcgtggtgaccgtgacccaggactcct
ccctgcaggacggcgagttcatctacaaggtgaagctgcgcggcaccaacttcccctccgacggccccgtaatgcagaagaagaccatgggctgggaggcctcctccgagcg
gatgtaccccgaggacggcgccctgaagggcgagatcaagcagaggctgaagctgaaggacggcggccactacgacgctgaggtcaagaccacctacaaggccaagaagc
ccgtgcagctgcccggcgcctacaacgtcaacatcaagttggacatcacctcccacaacgaggactacaccatcgtggaacagtacgaacgcgccgagggccgccactccac
cggcggcatggacgaactgtacaagtgaTGATAGACCAGCCTCAAGAACACCCGAATGGAGTCTCTAAGCTACATAATACC
AACTTACACTTTACAAAATGTTGTCCCCCAAAATGTAGCCATTCGTATCTGCTCCTAATAAAAAGAAAGTTT
CTTCACATTCTAAAAAAAAAAAAAAAAAAAAAAAAAAAAAAAAAAAAAAAAAAAAAAAAAAAAAAAAAA
AAAAAAAAAAAAAAAAAAAAAAAAAAAAAAAAAAAAAAAAAAAAAAAAAAAAAAAAAAAAAAAAAA

***SARS-CoV-2 spike***

TAATACGACTCACTATAAGGCTTGTTCTTTTTGCAGAAGCTCAGAATAAACGCTCAACTTTGgccaccatgttcgtgttc
ctggtgctgctgcctctggtgtccagccagtgtgtgaacctgaccaccagaacacagctgcctccagcctacaccaacagctttaccagaggcgtgtactaccccgacaaggtgtt
cagatccagcgtgctgcactctacccaggacctgttcctgcctttcttcagcaacgtgacctggttccacgccatccacgtgtccggcaccaatggcaccaagagattcgacaacc
ccgtgctgcccttcaacgacggggtgtactttgccagcaccgagaagtccaacatcatcagaggctggatcttcggcaccacactggacagcaagacccagagcctgctgatcgt
gaacaacgccaccaacgtggtcatcaaagtgtgcgagttccagttctgcaacgaccccttcctgggcgtctactaccacaagaacaacaagagctggatggaaagcgagttccg
ggtgtacagcagcgccaacaactgcaccttcgagtacgtgtcccagcctttcctgatggacctggaaggcaagcagggcaacttcaagaacctgcgcgagttcgtgtttaagaac
atcgacggctacttcaagatctacagcaagcacacccctatcaacctcgtgcgggatctgcctcagggcttctctgctctggaacccctggtggatctgcccatcggcatcaacatc
acccggtttcagacactgctggccctgcacagaagctacctgacacctggcgatagcagcagcggatggacagctggtgccgccgcttactatgtgggctacctgcagcctaga
accttcctgctgaagtacaacgagaacggcaccatcaccgacgccgtggattgtgctctggatcctctgagcgagacaaagtgcaccctgaagtccttcaccgtggaaaagggca
tctaccagaccagcaacttccgggtgcagcccaccgaatccatcgtgcggttccccaatatcaccaatctgtgccccttcggcgaggtgttcaatgccaccagattcgcctctgtgt
acgcctggaaccggaagcggatcagcaattgcgtggccgactactccgtgctgtacaactccgccagcttcagcaccttcaagtgctacggcgtgtcccctaccaagctgaacga
cctgtgcttcacaaacgtgtacgccgacagcttcgtgatccggggagatgaagtgcggcagattgcccctggacagacaggcaagatcgccgactacaactacaagctgcccga
cgacttcaccggctgtgtgattgcctggaacagcaacaacctggactccaaagtcggcggcaactacaattacctgtaccggctgttccggaagtccaatctgaagcccttcgagc
gggacatctccaccgagatctatcaggccggcagcaccccttgtaacggcgtggaaggcttcaactgctacttcccactgcagtcctacggctttcagcccacaaatggcgtggg
ctatcagccctacagagtggtggtgctgagcttcgaactgctgcatgcccctgccacagtgtgcggccctaagaaaagcaccaatctcgtgaagaacaaatgcgtgaacttcaact
tcaacggcctgaccggcaccggcgtgctgacagagagcaacaagaagttcctgccattccagcagtttggccgggatatcgccgataccacagacgccgttagagatccccag
acactggaaatcctggacatcaccccttgcagcttcggcggagtgtctgtgatcacccctggcaccaacaccagcaatcaggtggcagtgctgtaccaggacgtgaactgtaccg
aagtgcccgtggccattcacgccgatcagctgacacctacatggcgggtgtactccaccggcagcaatgtgtttcagaccagagccggctgtctgatcggagccgagcacgtga
acaatagctacgagtgcgacatccccatcggcgctggaatctgcgccagctaccagacacagacaaacagccctcggagagccagaagcgtggccagccagagcatcattgc
ctacacaatgtctctgggcgccgagaacagcgtggcctactccaacaactctatcgctatccccaccaacttcaccatcagcgtgaccacagagatcctgcctgtgtccatgacca
agaccagcgtggactgcaccatgtacatctgcggcgattccaccgagtgctccaacctgctgctgcagtacggcagcttctgcacccagctgaatagagccctgacagggatcg
ccgtggaacaggacaagaacacccaagaggtgttcgcccaagtgaagcagatctacaagacccctcctatcaaggacttcggcggcttcaatttcagccagattctgcccgatcc
tagcaagcccagcaagcggagcttcatcgaggacctgctgttcaacaaagtgacactggccgacgccggcttcatcaagcagtatggcgattgtctgggcgacattgccgccag
ggatctgatttgcgcccagaagtttaacggactgacagtgctgcctcctctgctgaccgatgagatgatcgcccagtacacatctgccctgctggccggcacaatcacaagcggct
ggacatttggagcaggcgccgctctgcagatcccctttgctatgcagatggcctaccggttcaacggcatcggagtgacccagaatgtgctgtacgagaaccagaagctgatcgc
caaccagttcaacagcgccatcggcaagatccaggacagcctgagcagcacagcaagcgccctgggaaagctgcaggacgtggtcaaccagaatgcccaggcactgaacac
cctggtcaagcagctgtcctccaacttcggcgccatcagctctgtgctgaacgatatcctgagcagactggaccctcctgaggccgaggtgcagatcgacagactgatcacaggc
agactgcagagcctccagacatacgtgacccagcagctgatcagagccgccgagattagagcctctgccaatctggccgccaccaagatgtctgagtgtgtgctgggccagag
caagagagtggacttttgcggcaagggctaccacctgatgagcttccctcagtctgcccctcacggcgtggtgtttctgcacgtgacatatgtgcccgctcaagagaagaatttcac
caccgctccagccatctgccacgacggcaaagcccactttcctagagaaggcgtgttcgtgtccaacggcacccattggttcgtgacacagcggaacttctacgagccccagatc
atcaccaccgacaacaccttcgtgtctggcaactgcgacgtcgtgatcggcattgtgaacaataccgtgtacgaccctctgcagcccgagctggacagcttcaaagaggaactgg
acaagtactttaagaaccacacaagccccgacgtggacctgggcgatatcagcggaatcaatgccagcgtcgtgaacatccagaaagagatcgaccggctgaacgaggtggcc
aagaatctgaacgagagcctgatcgacctgcaagaactggggaagtacgagcagtacatcaagtggccctggtacatctggctgggctttatcgccggactgattgccatcgtgat
ggtcacaatcatgctgtgttgcatgaccagctgctgtagctgcctgaagggctgttgtagctgtggcagctgctgcaagttcgacgaggacgattctgagcccgtgctgaagggcg
tgaaactgcactacacatgaTGATAGACCAGCCTCAAGAACACCCGAATGGAGTCTCTAAGCTACATAATACCAACTTA
CACTTTACAAAATGTTGTCCCCCAAAATGTAGCCATTCGTATCTGCTCCTAATAAAAAGAAAGTTTCTTCAC
ATTCTAAAAAAAAAAAAAAAAAAAAAAAAAAAAAAAAAAAAAAAAAAAAAAAAAAAAAAAAAAAAAAA
AAAAAAAAAAAAAAAAAAAAAAAAAAAAAAAAAAAAAAAAAAAAAAAAAAAAAAAAAAAAA

***Anti-HER2 heavy chain***

TAATACGACTCACTATAAGGCTTGTTCTTTTTGCAGAAGCTCAGAATAAACGCTCAACTTTGgccaccatgagggcttg
gatcttctttctgctctgcctggccgggcgcgccttggccgaagttcaactggtagagagtggaggtgggcttgtgcaaccaggcggatccttgcgactgtcctgcgccgcttcag
gcttcaacatcaaggacacctacatccattgggtccgccaggcaccaggaaaaggtcttgaatgggtggccagaatctaccctactaacggttacaccagatatgcagactccgtt
aaggggcgatttaccatttcagcagacacctctaagaacaccgcttacctgcagatgaactcacttcgagctgaggacaccgccgtttactattgcagcagatggggcggtgacgg
cttctacgctatggattactggggacaggggactttggtaactgtgagtagtgcatctacaaaggggccaagcgtgttcccacttgccccatcttctaaaagcacctcaggagggac
tgcagccttgggttgcttggttaaagattattttccagagcctgtaactgtatcctggaatagtggggccctcacaagcggagtacatactttccctgcagtattgcagtctagtggact
ctactctctcagcagtgtagtgaccgtaccttccagttcacttggaacacagacctatatttgcaatgtgaatcataagccatctaatactaaagtggataagaaagtggagcctaaatc
ttgtgacaagactcatacatgccctccctgccctgcccctgaactgttgggagggccctctgtatttctcttcccccctaaaccaaaggacaccctgatgatcagtcgaactcctgag
gtgacttgtgtggttgttgacgtgtcacatgaggatcccgaagtgaaattcaactggtacgtcgatggagtagaggtacacaatgcaaagacaaaacctagggaggaacagtataa
ttctacctatagagtggtgtctgttctcacagttctccatcaagactggttgaacggtaaagaatataaatgcaaagtctccaataaggctttgcccgctcccattgaaaaaacaatcag
taaagccaaaggccagccacgcgaaccacaggtctacacccttccaccatctcgcgaagaaatgactaagaatcaagtgtcactcacatgcctcgtcaagggcttttacccttctg
atattgcagttgaatgggagtctaacgggcagcccgagaataattacaagactaccccccccgtccttgactctgatggcagctttttcctgtactcaaaattgactgtggacaagtct
cgatggcaacagggtaatgttttctcctgtagcgtaatgcacgaggctcttcataaccattatacccaaaaatctctttcattgtcccctggaaaaggctctgggggagggagcggtg
gttccggaggcggaggctcaggggcggtgcagttggtcgagagcggcggagggctagtgcaagcaggcggctctttacgcctgtcttgcgccgcaagtggtttttccttcgatg
attacgccctgggttggtttaggcaggcccctgggaaagaacccgaaggcctgtcttgtatcagtagttcagacggatccacatggtatgctgactccgtgaagggccggttcacg
atttcttcagataacgcaaaaaacacagtctatcttcagatgaatagcctcaagccagaggacactgccgtgtactactgctcggctatatatagactgtcatgtagcgtagttcgacc
gactatccgttacgctctcgactattgggggcaaggaacccaggtgaccgtttccagctgaTGATAGACCAGCCTCAAGAACACCCGAATGGAGT
CTCTAAGCTACATAATACCAACTTACACTTTACAAAATGTTGTCCCCCAAAATGTAGCCATTCGTATCTGCTC
CTAATAAAAAGAAAGTTTCTTCACATTCTAAAAAAAAAAAAAAAAAAAAAAAAAAAAAAAAAAAAAAAAA
AAAAAAAAAAAAAAAAAAAAAAAAAAAAAAAAAAAAAAAAAAAAAAAAAAAAAAAAAAAAAAAAAAAA
AAAAAAAAAAAAAAA

***Anti-HER2 light chain***

TAATACGACTCACTATAAGGCTTGTTCTTTTTGCAGAAGCTCAGAATAAACGCTCAACTTTGgccaccatgagggcttg
gatcttctttctgctctgcctggccgggcgcgccttggccgatattcagatgactcagagccccagcagcctgtctgctagcgttggggatagagtcactataacatgtcgggcttcc
caggatgtgaatactgctgtcgcttggtatcaacagaagcccggcaaggcaccaaaactgctgatatatagtgcctctttcctttactccggggttcccagtcgattctctggaagcc
gcagcggcactgatttcacacttactataagtagtctgcaacctgaggactttgctacatactactgccagcagcactatacaacacccccaactttcgggcaaggcactaaggtag
aaattaaaaggaccgttgctgctccatccgtctttatttttccaccatctgatgaacagttgaagagcggaacagcaagcgtcgtttgtctcctgaacaatttttacccacgagaggcaa
aagttcaatggaaggtagacaatgctcttcagagcggcaattcccaggagagcgtaaccgagcaggatagcaaagactctacatactctttgagttcaacccttaccctgagcaag
gctgattacgaaaaacacaaggtgtacgcttgcgaggtaacccatcagggattgtcatccccagtcacaaaatcattcaataggggcgagtgctgaTGATAGACCAGC
CTCAAGAACACCCGAATGGAGTCTCTAAGCTACATAATACCAACTTACACTTTACAAAATGTTGTCCCCCAA
AATGTAGCCATTCGTATCTGCTCCTAATAAAAAGAAAGTTTCTTCACATTCTAAAAAAAAAAAAAAAAAAA
AAAAAAAAAAAAAAAAAAAAAAAAAAAAAAAAAAAAAAAAAAAAAAAAAAAAAAAAAAAAAAAAAAAA
AAAAAAAAAAAAAAAAAAAAAAAAAAAAAAAAAAAAA

***TP53 TMG1***

TAATACGACTCACTATAAGGCTTGTTCTTTTTGCAGAAGCTCAGAATAAACGCTCAACTTTGgccaccatgtataagca
gagtcaacacatgacagaagtagtcaggcactgccctcatcacgaaaggtgcagtgactccgatggttctggcaatctcctggggcggaactcttttgaagttcatgtatgtgcatg
cccaggtcgcgataggcgcacagagtatatgtgcaattcttcttgcatgggcggtatgaatctgcgccctatacttacgattattacgttggaagactcatttgaagtcagggtgtgcg
cttgccctggacgcgactggagaaccgaagaggaaaatcttcggaagaaaggagaaagtggaaaccttctgggcagaaatagctttgaagtttgcgtgtgtgcatgcccaggac
gcgatcgccgaactgaacattacaattatatgtgtaatagctcttgcatgggatcaatgaaccgcaggcccattctcacaatcattaccctctaaTGATAGACCAGCCTC
AAGAACACCCGAATGGAGTCTCTAAGCTACATAATACCAACTTACACTTTACAAAATGTTGTCCCCCAAAAT
GTAGCCATTCGTATCTGCTCCTAATAAAAAGAAAGTTTCTTCACATTCTAAAAAAAAAAAAAAAAAAAAAA
AAAAAAAAAAAAAAAAAAAAAAAAAAAAAAAAAAAAAAAAAAAAAAAAAAAAAAAAAAAAAAAAAAAA
AAAAAAAAAAAAAAAAAAAAAAAAAAAAAA

***TP53 TMG2***

TAATACGACTCACTATAAGGCTTGTTCTTTTTGCAGAAGCTCAGAATAAACGCTCAACTTTGgccaccatgtacatgtgt
aatagctcctgtatgggagggatgaaccagagaccgatattgactataataacccttgaagacagtcactacaactacatgtgcaattcatcctgcatgggagacatgaatcggcgc
cctattctgactatcatcactttgtcagggaatttgctgggacgcaacagttttgaagtgttggtatgcgcttgcccgggtcgggatcggagaacggagtatatgtgcaactcctcctg
catgggggggatgaactggagaccgattcttacaataatcaccctggaggactcagacagaaacacattcaggcactctgtcgtcgtaccatgcgagcctcctgaagtgggatct
gactgcacgaccataatgtgtaactcaagctgtatgggcgggatgaacagatccccaattctcacaataataacgctggaagattctagttaaTGATAGACCAGCCTC
AAGAACACCCGAATGGAGTCTCTAAGCTACATAATACCAACTTACACTTTACAAAATGTTGTCCCCCAAAAT
GTAGCCATTCGTATCTGCTCCTAATAAAAAGAAAGTTTCTTCACATTCTAAAAAAAAAAAAAAAAAAAAAA
AAAAAAAAAAAAAAAAAAAAAAAAAAAAAAAAAAAAAAAAAAAAAAAAAAAAAAAAAAAAAAAAAAAA
AAAAAAAAAAAAAAAAAAAAAAAAAAAAAA

### Supplementary Table Legends

**Table S1. Protein recovery with modified FLuc mRNA in RAW 264.7 macrophage lysates.** $Log_2$ fold changes compare each modified probe with unmodified mRNA without lysate subtraction. Protein annotations, raw and adjusted $P$ values and overlap assignments are provided for Figs. 2 and S1.

**Table S2. DNA templates for the reporter and multi-transcript blots.** Template lengths and GC contents include the T7 promoter and poly(A) tract. Gel lanes and blot panels correspond to Figs. 3, S2 and S3. The TP53 segments are mapped to human p53 (UniProt P04637).

**Table S3. dsRNA estimates, eGFP expression and A549-Dual reporter measurements.** Values are means for ten eGFP mRNA preparations (Figs. 4 and S4). Purification ratios compare cellulose-purified with streamlined mRNA of the same chemistry. Spearman correlations are given with and without streamlined unmodified mRNA.

**Table S4. Mouse cohorts and controls for liver bioluminescence imaging.** Group and mouse identifiers are specific to each study. Treatment, dose, group size and reference groups are listed for Figs. 5, S6 and S7B. The April–May study key did not specify purification.

**Table S5. Liver photon flux at 10 µg within and across imaging cohorts.** Group means and SDs are given in photons/s at 6, 24 and 48 h. Ratios use time-matched unmodified controls (Figs. 5E and S7B). The February comparison uses group means within that cohort. Figure 5F uses control-normalized values across cohorts.

**Table S6. Dose dependence of hepatic luciferase expression from $ac^4C/hm^5U$ mRNA.** Ratios compare mean liver photon flux at 40 and 10 µg. Both cellulose-purified groups were imaged in February. The two streamlined 40 µg groups from September (G5 in Fig. 5G and G10) share the February 10 µg reference.
